# Breaking the shell illusion: testing shell-based diagnoses with molecular data reveals two new *Magallana* synonymies and recurrent misidentification in cupped oysters

**DOI:** 10.64898/2026.12.06.771691

**Authors:** Daniele Salvi, Matteo Garzia, Nguyên Ngoc Thach, Philippe Bouchet

## Abstract

Morphological diagnosability is central to species taxonomy, yet conspicuous differences in form need not reflect independently evolving lineages. In cupped oysters, extensive shell plasticity challenges the reproducibility and transferability of shell characters used to diagnose species. We tested the taxonomic distinctiveness of two Vietnamese *Magallana* species recently described on morphological grounds, using COI and 16S sequences from holotype-associated and topotypic material. Sequence similarity, genetic distances and phylogenetic analyses consistently place *M. markushuberi* within *M. angulata* and *M. valentichscotti* within *M. belcheri*, establishing both as junior synonyms. Our broader review and reanalysis document 34 molecular reassessments, drawing on 23 published studies and the present work, spanning species-level misidentifications, generic misplacements and subfamily-level misclassifications, with consequences extending beyond taxonomy to phylogenetic artefacts and misleading biogeographic interpretations. Taken together, these findings challenge the general applicability of shell-based species diagnoses across Crassostreinae. To enable reproducible molecular testing, we assembled a taxonomically curated COI–16S phylogenetic framework covering 20 of 23 accepted crassostreine species. Morphological diagnoses should therefore be treated as testable hypotheses of species distinctiveness, to be assessed against molecular evidence of independently evolving lineages.

## Introduction

Taxonomic diagnoses define the characters by which names can be reproducibly applied to organisms. Morphology has traditionally provided the main source of such characters and remains indispensable for documenting biodiversity, comparing specimens and linking living taxa to historical collections and name-bearing types (Dayrat, 2005; Will *et al*., 2005; Padial *et al*., 2010). Yet visible difference, species diagnosis and species delimitation are not equivalent (De Queiroz, 2007; Padial *et al*., 2010). In groups affected by convergence, phenotypic plasticity, ontogenetic change or broad intraspecific variation, morphology may provide few stable and transferable diagnostic characters (Bickford *et al*., 2007; Schlick-Steiner *et al*., 2010). In these cases, molecular data provide independent evidence to test taxonomic identifications, species boundaries and diagnostic hypotheses, especially where morphological diagnosability is weak or hidden diversity may occur (Hebert *et al*., 2003; Puillandre *et al*., 2012; Jörger & Schrödl, 2013).

Cupped oysters of the subfamily Crassostreinae offer a compelling example of these taxonomic challenges. They include reef-forming species that structure coastal and estuarine ecosystems (Beck *et al*., 2011; Grabowski *et al*., 2012; Al-Kandari *et al*., 2021), support local fisheries and include some of the most important molluscan species in global aquaculture (Botta *et al*., 2020; Chávez-Villalba *et al*., 2021), making accurate species identification essential for both basic and applied research. However, oyster shell shape is highly plastic, reflecting growth stage and local habitat conditions such as substrate, tidal regime, hydrodynamics and sedimentation (Harry, 1985; Seilacher *et al*., 1985; Salvi *et al*., 2014; Alma *et al*., 2024). This plasticity complicates taxonomic practice because similar shell phenotypes may mask distinct species, whereas divergent morphotypes may represent environmental, ontogenetic or intraspecific variation rather than independent evolutionary lineages (e.g. Pagenkopp Lohan *et al*., 2015; Treviño *et al*., 2025). The key issue is therefore not whether morphology is useful for describing oyster diversity, but whether shell characters alone provide reproducible diagnoses for species identification and delimitation.

Molecular studies have shown that this problem is not restricted to isolated difficult species, but extends across taxonomic levels in Ostreidae and Crassostreinae. At deeper ranks, morphology-based arrangements of Ostreidae and Crassostreinae have been repeatedly revised, affecting the delimitation of subfamilies and genera formerly based on simplified shell and anatomical traits (Harry, 1985; Littlewood, 1994; Malchus, 1998; Foighil & Taylor, 2000; Salvi *et al*., 2014; Raith *et al*., 2015; Salvi & Mariottini, 2017). Within Crassostreinae, phylogenetic evidence and molecular phenotypes support the current three-genus classification (MolluscaBase eds., 2026a) (MolluscaBase eds. 2026a), in which the deeply divergent lineages are recognized as *Crassostrea*, *Magallana* and *Talonostrea* (Salvi *et al*., 2014, 2022a,b; Salvi & Mariottini, 2017, 2021; Willan, 2021; Spencer *et al*., 2022). An alternative inclusive *Crassostrea* has been advocated partly on the basis of morphological conservatism and the limited transferability of genus-level shell diagnoses (Bayne *et al*., 2017, 2019; Sigwart *et al*., 2021). At the species level, molecular data have likewise shown that shell-based diagnoses may over-split phenotypic variation or fail to recognize distinct lineages, leading to revised identifications, synonymies and recognition of overlooked diversity (e.g. Lam & Morton, 2003; Wang *et al*., 2004, 2008; Hsiao *et al*., 2016; Al-Kandari *et al*., 2021).

Despite this accumulating evidence, new cupped-oyster species continue to be described primarily on morphological grounds (Amaral & Simone, 2014; Thach, 2018). This reflects practical constraints as much as taxonomic tradition: many poorly resolved crassostreine names and species complexes occur across tropical, subtropical and warm-temperate regions, where access to comparative collections, historical type material, fresh DNA-grade specimens and, in some contexts, molecular facilities may be uneven or limited, and many historical names remain anchored to shell morphology alone. At the same time such morphology-based species descriptions have been cited as evidence that crassostreine species retain clear morpho-anatomical diagnoses and that the limited applicability of morphological diagnoses to oysters may have been overstated (Sigwart *et al*., 2021). These cases provide an empirical opportunity: when newly proposed shell-based diagnoses can be tested using molecular data from type or topotypic material, do they correspond to independently delimited evolutionary lineages?

We address this test directly using the two recently described Vietnamese *Magallana* species, *M. markushuberi* and *M. valentichscotti*. These taxa were described on morphological grounds from a region of high crassostreine diversity where several congeners may occur in sympatry or close geographic proximity. Their holotypes are preserved at the Muséum National d’Histoire Naturelle of Paris and freshly collected topotypic material was available from their type localities, allowing a direct molecular assessment of their taxonomic status. We generated mitochondrial COI and 16S rRNA sequences from holotype and topotype material and compared them with reference sequences of Indo-Pacific *Magallana* using BLAST searches, genetic distances and phylogenetic analyses. We then placed this case in a broader Crassostreinae context through a comprehensive literature review and reanalysis of published data, compiling instances in which molecular evidence led to reassessments of shell-based identifications, including species-level misidentifications, synonymizations, generic misplacements and subfamily-level misclassifications. Finally, we assembled a curated molecular framework for described crassostreine species to provide a traceable comparative reference for evaluating putative new taxa and problematic sequence labels. By combining sequence data from name-bearing and topotypic material with a broader assessment of the prevalence and taxonomic extent of molecular reassessments in Crassostreinae, we evaluate whether shell-based diagnoses provide reliable species-level identifications in cupped oysters and discuss the implications for integrative taxonomy in oysters.

## Material and Methods

### Magallana markushuberi *and* M. valentichscotti *sampling*

Specimens used for molecular analyses consisted of residual dry tissues associated with the holotype shells deposited at the Museum National d’Histoire Naturelle of Paris (MNHN; Fig. 1), and freshly collected topotypic specimens from the type locality of *Magallana markushuberi* and *M. valentichscotti*. This sampling design allowed us to test the taxonomic identity of the name-bearing specimens directly and to compare them with specimens from the same localities used in the original morphological descriptions.

**Figure 1.**
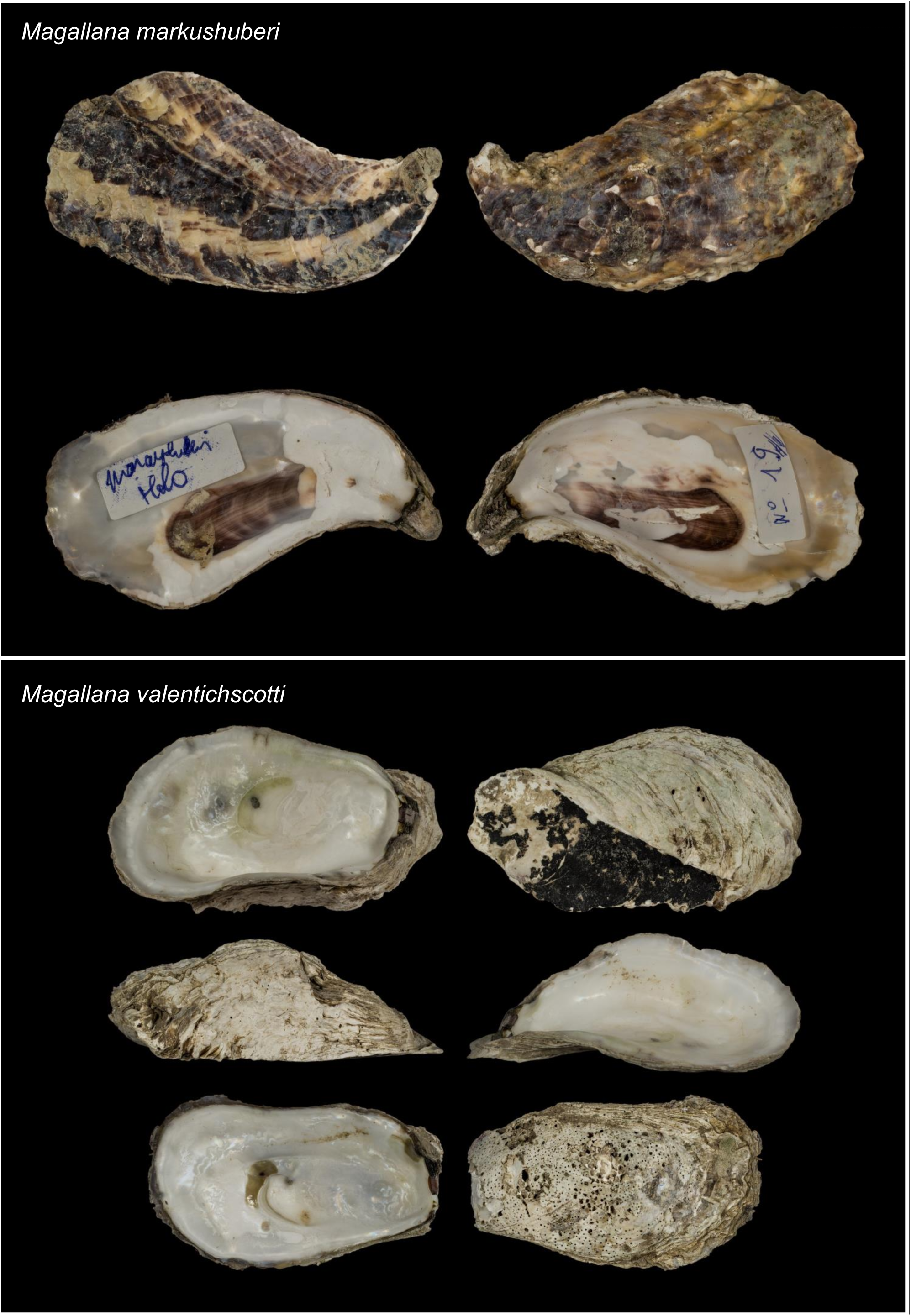
Holotype shells of the two Vietnamese *Magallana* species molecularly reassessed in this study. Upper panel: *Magallana markushuberi* Thach, 2018 (MNHN-IM-2000-34035), external and internal views of both valves. Lower panel: *Magallana valentichscotti* Thach, 2018 (MNHN-IM-2000-34036), external, internal and lateral shell views. Photographs © Muséum national d’Histoire naturelle (MNHN), Paris, France.

Residual dry tissues from holotypes were removed from the inner shell surface using sterile scalpels and fine forceps and stored in absolute ethanol at 4°C until DNA extraction. Sampling was restricted to dry adherent organic residues in order to avoid damage to diagnostic shell characters of the name-bearing specimens. The quantity of available tissues varied between the two holotypes: a small piece of dry mantle was taken from the shell of *M. markushuberi* holotype MNHN-IM-2000-34035, while a small quantity of encrusted tissues (dust) was taken from the shell of the *M. valentichscotti* holotype MNHN-IM-2000-34036.

Fresh topotypic specimens were collected and identified by one of the authors, Nguyên Ngoc Thach, in 2022 at the type locality of each species, at the same sites from which the holotypes had been collected by the author for the original descriptions. Three specimens of *M. markushuberi* were collected from Nha Trang area (Khánh Hoa Province, Central Vietnam) and three specimens of *M. valentichscotti* from Duyên Hài (formerly called Can Giò; Hochiminh City, southern Vietnam). Specimens were levered open, and part of the adductor muscle and mantle were excised and fixed in pure ethanol.

Residual dry tissue was isolated from holotype shells at the MNHN, whereas fresh topotypic tissues were processed independently at the University of L’Aquila. Holotype-derived material and fresh tissues were therefore handled in physically separated workflows, and extraction blanks were included to monitor possible contamination. All specimens used for the taxonomic assessment are deposited in the MNHN and voucher numbers, collection localities, tissue source and GenBank accession numbers are reported in Table 1.

**Table 1.**
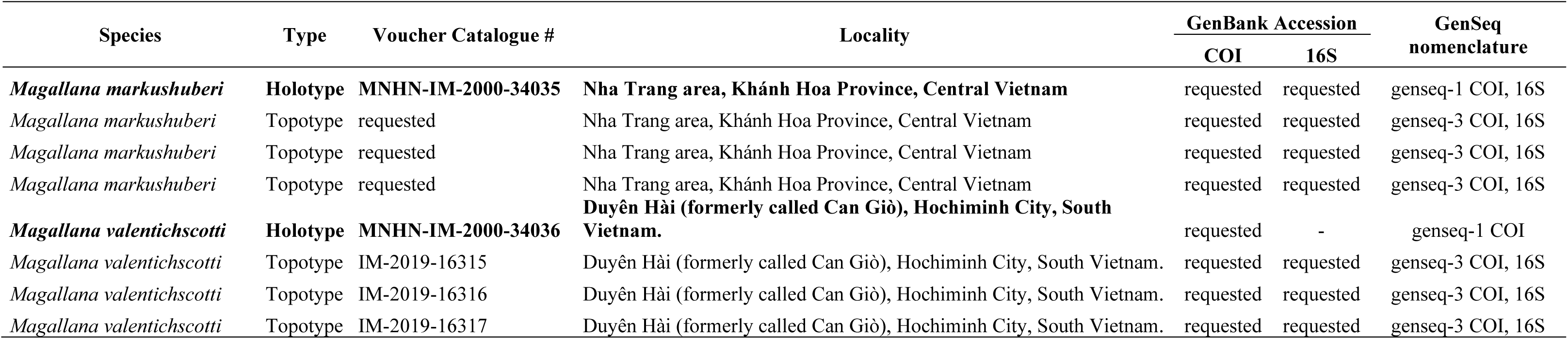
Voucher catalog number and sampling locality for holotype (in bold) and topotype specimens of *Magallana markushuberi* and *Magallana valentichscotti* analysed in this study. Genbank accession number and GenSeq nomenclature (after Chakrabarty *et al*. 2013) for genetic sequences obtained are reported.

| **Species** | **Type** | **Voucher Catalogue #** | **Locality** | **GenBank Accession** |  | **GenSeq nomenclature** |
|  |  |  |  | **COI** | **16S** |  |
|---|---|---|---|---|---|---|
| ***Magallana markushuberi*** | **Holotype** | **MNHN-IM-2000-34035** | **Nha Trang area, Khánh Hoa Province, Central Vietnam** | requested | requested | genseq-1 COI, 16S |
| *Magallana markushuberi* | Topotype | requested | Nha Trang area, Khánh Hoa Province, Central Vietnam | requested | requested | genseq-3 COI, 16S |
| *Magallana markushuberi* | Topotype | requested | Nha Trang area, Khánh Hoa Province, Central Vietnam | requested | requested | genseq-3 COI, 16S |
| *Magallana markushuberi* | Topotype | requested | Nha Trang area, Khánh Hoa Province, Central Vietnam | requested | requested | genseq-3 COI, 16S |
| ***Magallana valentichscotti*** | **Holotype** | **MNHN-IM-2000-34036** | **Duyên Hài (formerly called Can Giò), Hochiminh City, South Vietnam.** | requested | - | genseq-1 COI |
| *Magallana valentichscotti* | Topotype | IM-2019-16315 | Duyên Hài (formerly called Can Giò), Hochiminh City, South Vietnam. | requested | requested | genseq-3 COI, 16S |
| *Magallana valentichscotti* | Topotype | IM-2019-16316 | Duyên Hài (formerly called Can Giò), Hochiminh City, South Vietnam. | requested | requested | genseq-3 COI, 16S |
| *Magallana valentichscotti* | Topotype | IM-2019-16317 | Duyên Hài (formerly called Can Giò), Hochiminh City, South Vietnam. | requested | requested | genseq-3 COI, 16S |

### DNA extraction, amplification and sequencing: new COI primers for Ostreidae

Total genomic DNA was extracted from alcohol-preserved tissues of the topotypic specimens following standard high-salt protocols (Evans, 1990). For tissue gathered from dry holotype shells we used the E.Z.N.A.® Mollusc DNA Kit (OMEGA Bio-tech), following the manufacturer recommendations. DNA was diluted in 80 µL of DNA-free water in the final step. Final DNA extracts from dry holotype shells were subjected to quantification using a Qubit 3.0 fluorometer (Thermo Fisher Scientific, Waltham, MA, USA) with the Qubit dsDNA HS Assay Kit. Extraction blanks and PCR negative controls were processed alongside holotype samples and amplified under the same conditions.

Two mitochondrial gene fragments were amplified by polymerase chain reaction (PCR), the barcode fragment of the cytochrome c oxidase subunit I (COI) and the 16S rRNA gene (16S). PCR tests using the universal COI primers (Folmer *et al*., 1994) showed a low amplification success rate, likely due to the high number of primer-template mismatches observed in several oyster species. Therefore, Ostreidae-specific COI primers were used to improve amplification success, particularly for limited and irreplaceable material such as type specimens. We designed new ostreid-specific degenerate primers based on an alignment of 3,844sequences mapped to the complete COI sequence of mitochondrial genome of *Magallana ariakensis* (GenBank accession HQ700934) in Geneious Prime 2023.1.1 (Biomatters Ltd., Auckland, New Zealand): osLCO1490 (5′–TIT CIA CIA AYC AYY TRG AYA TTG G–3′) and osHCO998-R (5′–ACR GTI GCI GCI CTR AAR TAA GCI CG–3′). In these primers, the letter I denotes inosine. The forward primer osLCO1490 is a modification of the degenerate primer jgLCO1490 proposed by Geller *et al*. (2013) and targets the same binding site as the universal barcode primer LCO1490 (Folmer *et al*., 1994). The reverse primer osHCO998-R binds to a region downstream of the binding site of the universal barcode primer HCO2198 (Folmer *et al*., 1994).

In addition, to increase the sensitivity and specificity of COI amplifications of holotypes, for these specimens we applied a nested protocol with two sequential amplification reactions. The first one using primers as above, the second one using the product of the first amplification reaction (1 ul of product diluted 1:100) as the template for the second PCR, and the primers osLCO139-F (5’ – ATT GGI AGI TTW TAY ATR GTI TTY GG - 3’) and osHCO2198 (5’ – TAI ACY TCI GGR TGI CCR CAA RAA ICA - 3’). The forward primer osLCO139-F binds a region placed downstream the Folmer primer LCO1490. The reverse primer osHCO2198 is a modification of the degenerated primer jgLHCO2198 proposed by Geller *et al*. (2013) and binds in the same position as the Folmer primer HCO2198. PCR cycling conditions were as follow: 94°C (3 min); [94°C (60 s), Ta (annealing temperature) (60 s), 72°C (60 s)] x 35 cycles; 72°C (10 min). Ta for the first primer pair (osLCO1490/osHCO998-R) was 51°C and for the second primer pair (osLCO139-F/osHCO2198) was 48°C. The 16S sequences were amplified using the universal primers 16Sar-L and 16Sbr-H (Palumbi *et al*., 1991) with same cycling protocol as for COI but with the Ta set at 52°C.

Sequencing of PCR products was carried out by the company GENEWIZ (https://www.genewiz.com), using the forward and reverse primers employed for amplification. The chromatograms of each sequence were manually edited and assembled into a consensus sequence using Geneious v. 11.0.12 (Biomatters Ltd., Auckland, New Zealand). The COI chromatograms did not show any double peak and the translated aminoacidic sequence did not have any stop codon, thus confirming that nuclear copies (pseudogenes) were not occurring in our mitochondrial COI sequence dataset. All COI sequences were trimmed to the homologous portion of the Folmer barcode region.

### Molecular species-level identification and phylogenetic analyses

Newly generated COI and 16S sequences were compared against the NCBI nucleotide database using NCBI BLASTn (Altschul *et al*., 1990) to determine the sequence identity. For each sequence the best BLASTn matches were recorded, retaining matches with sequence identity ≥ 99.5%. Uncorrected genetic distance between DNA sequences (*p*-distance) were calculated in MEGA12 (Kumar *et al*., 2024) using the pairwise deletion option.

The newly generated sequences of both gene fragments were aligned with sequences of four individuals for each of ten Indo-Pacific species of the genus *Magallana* plus the outgroup species *Talonostrea salpinx* (Al-Kandari *et al*., 2021), obtained from GenBank. Reference sequences were selected to maximize taxonomic coverage, sequence quality and reliability of species identification, giving priority to vouchered specimens, sequences from taxonomic or phylogenetic studies, and sequences with explicit locality information. GenBank accession numbers and voucher references for the DNA sequences used for phylogenetic analyses are reported in in Table S2 and Figure 2. Multiple sequence alignments were performed with MAFFT v.7 (Katoh & Standley, 2013) using the E-INS-i iterative refinement algorithm for 16S and a translation-guided check for COI to preserve the reading frame.

**Figure 2.**
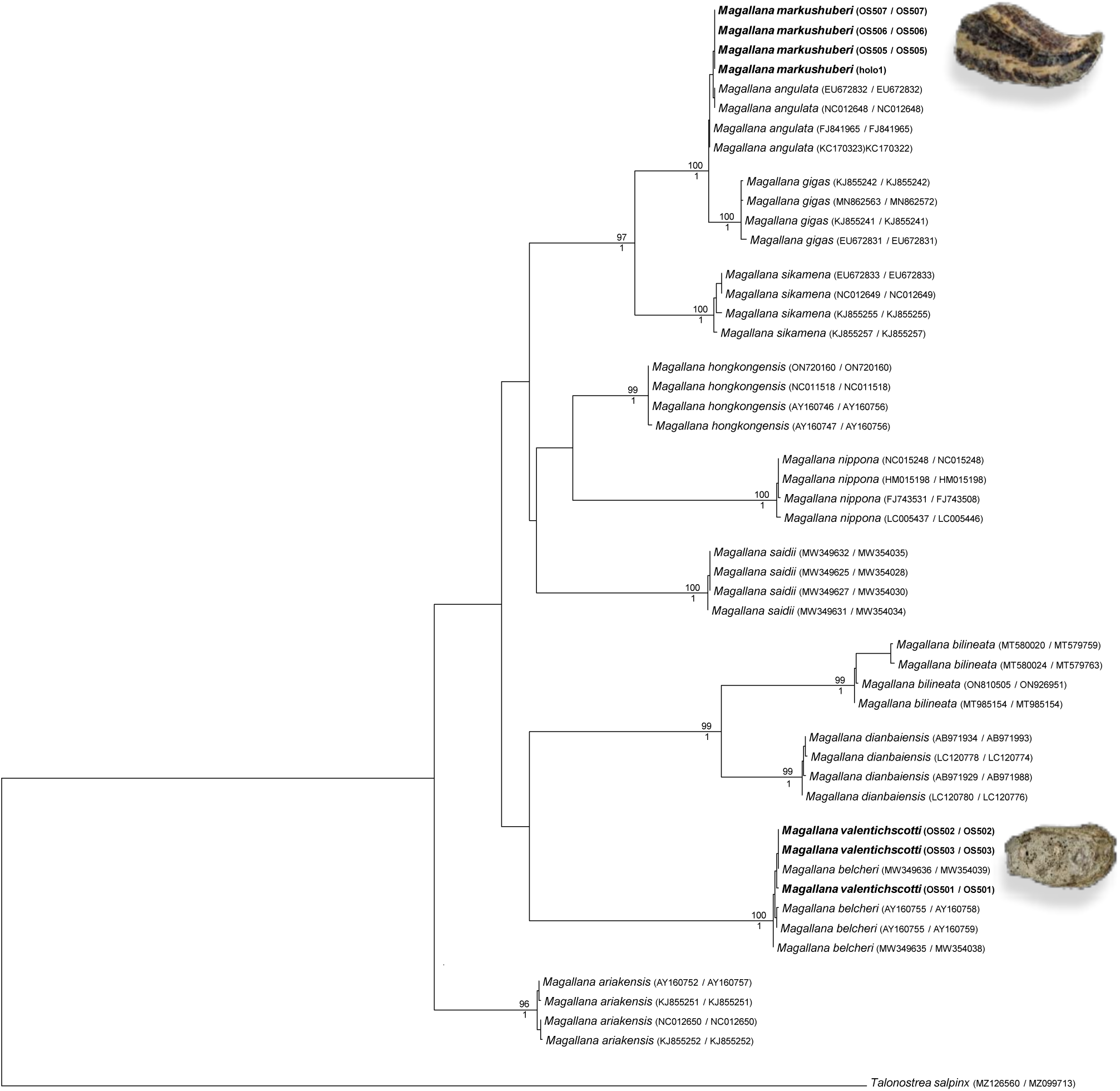
Maximum-Likelihood treeof *Magallana* cupped oysters based on concatenated mitochondrial DNA sequences (COI + 16S rRNA). *Talonostrea salpinx* was used as an outgroup. The Bayesian tree shows an identical topology. Bootstrap values (uBS) are reported above main nodes, Bayesian support (BPP) below nodes. Phylogenetic distance between *Magallana markushuberi* and *M. angulata* and between *M valentichscotti* and *M. belcheri* is close to zero.

The phylogenetic placement of *Magallana markushuberi* and *M. valentichscotti* within Crassostreinae was inferred through Maximum Likelihood (ML) and Bayesian inference analyses of both single-gene alignments and the concatenated COI+16S alignment. ML analyses were performed with IQ-TREE on the web server v. 1.6.12 (http://iqtree.cibiv.univie.ac.at/; Trifinopoulos *et al*., 2016) based on the best substitution model determined by the ModelFinder module (Kalyaanamoorthy *et al*., 2017) using edge-linked model under the cAIC criterion. For the concatenated alignment we used a partitioned model and implemented the best model for each gene partition. ML tree searches were based on the 20 best initial trees (out of 100 parsimony trees and the BIONJ generated) and until IQ-TREE cannot find a new best tree in the last 100 iterations (nstop=100). Node support was assessed with 1,000 pseudoreplicates of ultrafast bootstrapping (uBS).

Bayesian analyses were carried out with MrBayes v.3.2. (Ronquist *et al*., 2012), using for each gene partition the same substitution models selected by ModelFinder. We ran two Markov chains of two million generations each, sampled every 200 generations. Consensus trees (50% majority rule) and Bayesian posterior probability values (BPP) were calculated on trees sampled after a burn-in of 25%. Tracer v.1.7 (Rambaut *et al*., 2018) was used to check for run convergence and ESS values > 200. FigTree v.1.4.4 (http://tree.bio.ed.ac.uk/software/figtree/) was used to visualize the trees.

### Review of molecular reassessments in Crassostreinae

To evaluate the prevalence and taxonomic extent of molecular reassessments in Crassostreinae, we reviewed published studies in which cupped oysters originally identified or classified on morphological grounds were subsequently reassessed using molecular markers. We included cases involving species-level reidentification, synonymization or clarification of nominal taxa, as well as cases involving generic misplacement or subfamily-level misclassification. Targeted literature searches were carried out in Google Scholar, Web of Science and GenBank-linked publications using combinations of the terms [“Crassostrea” OR “Magallana” OR “Talonostrea” OR “Saccostrea” OR “Ostreidae” OR “Crassostreinae” OR “oyster” OR “true oyster] AND [“molecular identification” OR “DNA barcoding” OR “cox1” OR “COI” OR “16S” OR “phylogeny” OR “taxonomy” OR “misidentification” OR “synonymy” OR “species complex”]. Searches were complemented by screening references cited in relevant taxonomic, barcoding and phylogenetic studies, and by checking studies associated with GenBank records used in recent crassostreine molecular frameworks.

For each study, we recorded the reference, molecular markers employed, geographic origin of the analysed material, original morphology-based identification or classification, molecular reassessment, taxonomic level involved, and implications for systematics and biogeography. When the original morphological identification had been proposed in an earlier study, the corresponding reference was also recorded. We also included one molecular reassessment inferred in the present study by re-examining the published 28S sequences of Littlewood (1994) against current reference data; in this case, the original sequence labels used in that study were treated as the original identifications. Cases were treated conservatively: duplicate reports of the same reassessment were merged, and only cases for which the original and revised identifications could be traced to published evidence were retained.

### Building a curated molecular phylogenetic framework for Crassostreinae

To place the present molecular reassessment of *Magallana* species in the broader context of extant cupped oysters, we assembled a curated molecular framework of representative COI and 16S sequences, based on the list of accepted Crassostreinae species (MolluscaBase eds., 2026a). This framework was not intended as an exhaustive barcode library, but as a non-redundant phylogenetic and taxonomic comparison set, based on the same operational approach used in recent molecular assessments of the three crassostreine genera: *Magallana* in the present study, *Crassostrea* in Treviño *et al*. (2025), and *Talonostrea* in Al-Kandari *et al*. (2021). In these studies, morphology-based or uncertain identifications were evaluated through BLAST searches against public databases, genetic-distance comparisons and phylogenetic placement against representative sequences of described cupped-oyster species.

For each accepted species, up to four GenBank records per marker were retained, prioritizing sequences used in taxonomic or phylogenetic studies, records providing both COI and 16S from the same voucher when available, and sequences congruent with the main published mitochondrial cluster of the species. For all species, representative records were considered sufficient because intraspecific phylogenetic divergence is limited relative to interspecific divergence in the markers analysed here (Al-Kandari *et al*., 2021; Sigwart *et al*., 2021; Treviño *et al*., 2025).

## Results

### Sequence recovery from holotypes and topotypic specimens

We obtained sequences of the complete COI barcode fragment (648 bp) and 16S rRNA fragment (439 bp) from all fresh topotypic specimens. Specimens of *Magallana markushuberi* showed a single haplotype for both markers; specimens of *M. valentichscotti* showed two haplotypes, differing by a single nucleotide substitution at both markers.

From dry holotype shells, the DNA purification yield measured by fluorometric quantification was 2.62 ng/µL for *M. markushuberi* and 0,14 ng/µL for *M. valentichscotti*. We obtained COI and 16S sequences of the holotype of *M. markushuberi* that were identical to the haplotypes found in fresh topotypic specimens. For the holotype of *M. valentichscotti*, despite multiple attempts, we obtained COI and 16S sequences with high background noise along the primary trace, most likely because of the limited amount and quality of DNA available as template. These sequences were therefore treated conservatively and were not used as primary evidence for phylogenetic placement. However, for both markers the holotype sequences obtained by automated base-calling were very similar (identity >99%) to the sequences obtained from fresh topotypic *M. valentichscotti* specimens, further corroborating the taxonomic identity of those specimens. Details on sample data and GenBank accession numbers of sequences generated in this study are provided in Table 1 where we also report the GenSeq nomenclature for genetic sequences based on the taxonomic reliability of the source specimens following (Chakrabarty *et al*., 2013).

### Molecular identification by BLAST searches and genetic distances

Results of BLASTn searches using as queries the COI and the 16S sequences of topotypic specimens and the 16S sequence of the holotype specimen of *M. markushuberi* retrieved as best hits sequences assigned to *M. angulata* with a sequence identity of 100% for both COI and 16S (Table 2; see Supplementary Table S1 for the full list of hits with sequence identity ≥ 99.5%). The COI and the 16S sequences of topotypic specimens of *M. valentichscotti* retrieved as best hits sequences assigned to *M. belcheri* with a sequence identity of 100% for both COI and 16S (Table 3; Supplementary Table S1). One of the five best COI hits for *M. valentichscotti*, GenBank accession FJ262985, is reported in GenBank as *Crassostrea* (=*Magallana*) *gryphoides*. This sequence has not been published and was likely mislabelled since it is identical to other sequences annotated as *Magallana belcheri* (MW349636 and GU591436).

**Table 2.** Top 5 best hits of BLASTn results using as query the sequences of the barcoding fragments COI and 16S rRNA of *Magallana markushuberi* holotype MNHN-IM-2000-34035. Current scientific names according to MolluscaBase eds. (2026a).

| **Query sequence** | **Accession** | **Reported scientific name** | **Current scientific name** | **Isolate / Voucher** | **Country** | **% Pairwise Identity** | **Query coverage** | **Sequence lenght** |
|---|---|---|---|---|---|---|---|---|
| **COI sequence**<br>*Magallana markushuberi* | LC383462 | *Crassostrea angulata* | *Magallana angulata* | KU-14 | Japan: Wakayama | 100.00% | 100.00% | 650 |
|  | KP216776 | *Crassostrea angulata* | *Magallana angulata* | n.a. | n.a. | 100.00% | 100.00% | 650 |
|  | NC012648 | *Crassostrea angulata* | *Magallana angulata* | Cangtaiwh-9 | China: Taiwan | 99.80% | 100.00% | 650 |
|  | LC383458 | *Crassostrea angulata* | *Magallana angulata* | KU-6 | Japan: Wakayama | 99.80% | 100.00% | 650 |
|  | KP216771 | *Crassostrea angulata* | *Magallana angulata* | n.a. | n.a. | 99.80% | 100.00% | 650 |
| **16S sequence**<br>*Magallana markushuberi* | MH997922 | *Crassostrea angulata* | *Magallana angulata* | n.a. | China: Wenzhou, Zhejiang | 100.00% | 100.00% | 437 |
|  | KY446769 | *Crassostrea angulata* | *Magallana angulata* | n.a. | n.a. | 100.00% | 100.00% | 437 |
|  | KY081322 | *Crassostrea angulata* | *Magallana angulata* | MIEE2015-15CA1 | n.a. | 100.00% | 98.17% | 429 |
|  | KX345694 | *Crassostrea angulata* | *Magallana angulata* | CAN_1 | n.a. | 100.00% | 99.54% | 435 |
|  | KJ855249 | *Crassostrea angulata* | *Magallana angulata* | DA01 | China: Dong'an, Xiamen, Fujian | 100.00% | 100.00% | 437 |

**Table 3.** Top 5 best hits of BLASTn results using as query the sequences of the barcoding fragments COI and 16S rRNA of *Magallana valentichscotti* topotype, voucher OS501. Current scientific names according to MolluscaBase eds. (2026a).

| **Query sequence** | **Accession** | **Reported scientific name** | **Current scientific name** | **Isolate / Voucher** | **Country** | **% Pairwise Identity** | **Query coverage** | **Sequence lenght** |
|---|---|---|---|---|---|---|---|---|
| **COI sequence**<br>*Magallana valentichscotti* | MW349636 | *Crassostrea belcheri* | *Magallana belcheri* | UPMMC0008 | Malaysia | 100.00% | 90.92% | 591 |
|  | GU591436 | *Crassostrea belcheri* | *Magallana belcheri* | TW01 | Malaysia | 100.00% | 89.38% | 581 |
|  | FJ262985 | *Crassostrea gryphoides* | *Magallana cuttackensis* | WBO 3705 | India: Sunderbans | 100.00% | 96.00% | 624 |
|  | MH051332 | *Crassostrea belcheri* | *Magallana belcheri* | n.a. | Vietnam: Can Gio | 99.80% | 100.00% | 650 |
|  | GU591467 | *Crassostrea belcheri* | *Magallana belcheri* | K14 | Malaysia | 99.80% | 89.38% | 581 |
| **16S sequence**<br>*Magallana valentichscotti* | MW354039 | *Crassostrea belcheri* | *Magallana belcheri* | UPMMC0008 | Malaysia | 100.00% | 99.54% | 435 |
|  | MH051332 | *Crassostrea belcheri* | *Magallana belcheri* | n.a. | Vietnam: Can Gio | 100.00% | 100.00% | 437 |
|  | KX961679 | *Crassostrea belcheri* | *Magallana belcheri* | C | Myanmar | 99.80% | 100.00% | 437 |
|  | KX961674 | *Crassostrea belcheri* | *Magallana belcheri* | Z | Myanmar | 99.80% | 100.00% | 437 |
|  | MW354042 | *Crassostrea belcheri* | *Magallana belcheri* | UPMMC0011 | Malaysia | 99.80% | 99.54% | 435 |

### Phylogenetic placement and taxonomic reassessment of the Vietnamese taxa

Phylogenetic analyses based on single gene alignments and on the concatenated alignment and on different methods (ML and BI) gave congruent results (Figure 2). In all phylogenetic trees, *Magallana markushuberi* holotype and topotypic specimens were nested within the *M. angulata* clade and *Magallana valentichscotti* topotypic specimens were nested within the *M. belcheri* clade with maximum node support (uBS=100; BPP =1.0). Phylogenetic divergence between *M. markushuberi* and *M. angulata* specimens and between *M. valentichscotti* and *M. belcheri* specimens was not detectable at the analysed markers, with terminal branches within these clades close to zero.

On the basis of concordant BLASTn searches, genetic distances and phylogenetic placement, the two Vietnamese nominal taxa do not represent independently delimited molecular lineages. We therefore treat *Magallana markushuberi* Thach, 2018 as a junior synonym of *M. angulata* (Lamarck, 1819), and *Magallana valentichscotti* Thach, 2018 as a junior synonym of *M. belcheri* (G. B. Sowerby II, 1871).

### Molecular reassessment of cupped-oyster identifications

The review and reanalysis recovered 34 cases based on 23 published studies and the present study in which molecular data led to taxonomic reassessment of morphologically identified cupped oysters (Table 4). Most reassessment occurred at the species level, either as direct misidentifications (n = 18) or as cases of species uncertainty subsequently resolved by molecular evidence (n = 7). Molecular data also exposed six genus-level and three subfamily-level misclassifications, showing that taxonomic discordance associated with shell-based identification is not restricted to species boundaries. The subfamily-level cases included the published reassessment of a mitogenome originally assigned to *Alectryonella plicatula* as *Magallana gigas*, and the retrospective reassessment of the 28S sequences of Littlewood (1994) performed here. In this case, following the same logic of molecular validation applied by Salvi *et al*. (2021), comparison with current reference data indicates that two sequences labelled as *Crassostrea rhizophorae* and *C. virginica* are instead attributable to the *Saccostrea cucullata* complex, so that the apparent non-monophyly involving *Saccostrea* and *Crassostrea* (Littlewood, 1994) is best interpreted as a sequence-label artefact rather than as evidence of subfamily-level non-monophyly

**Table 4.**
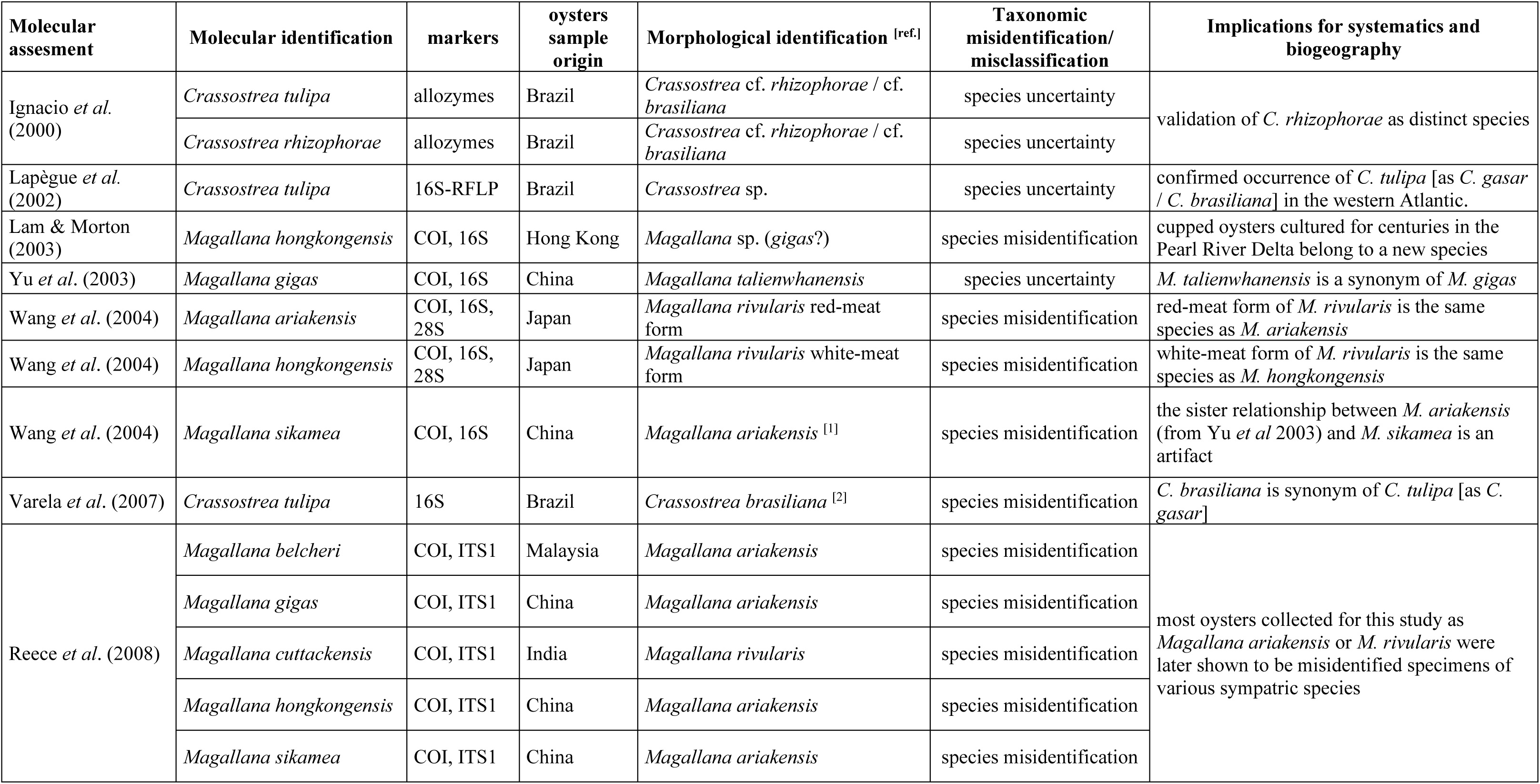
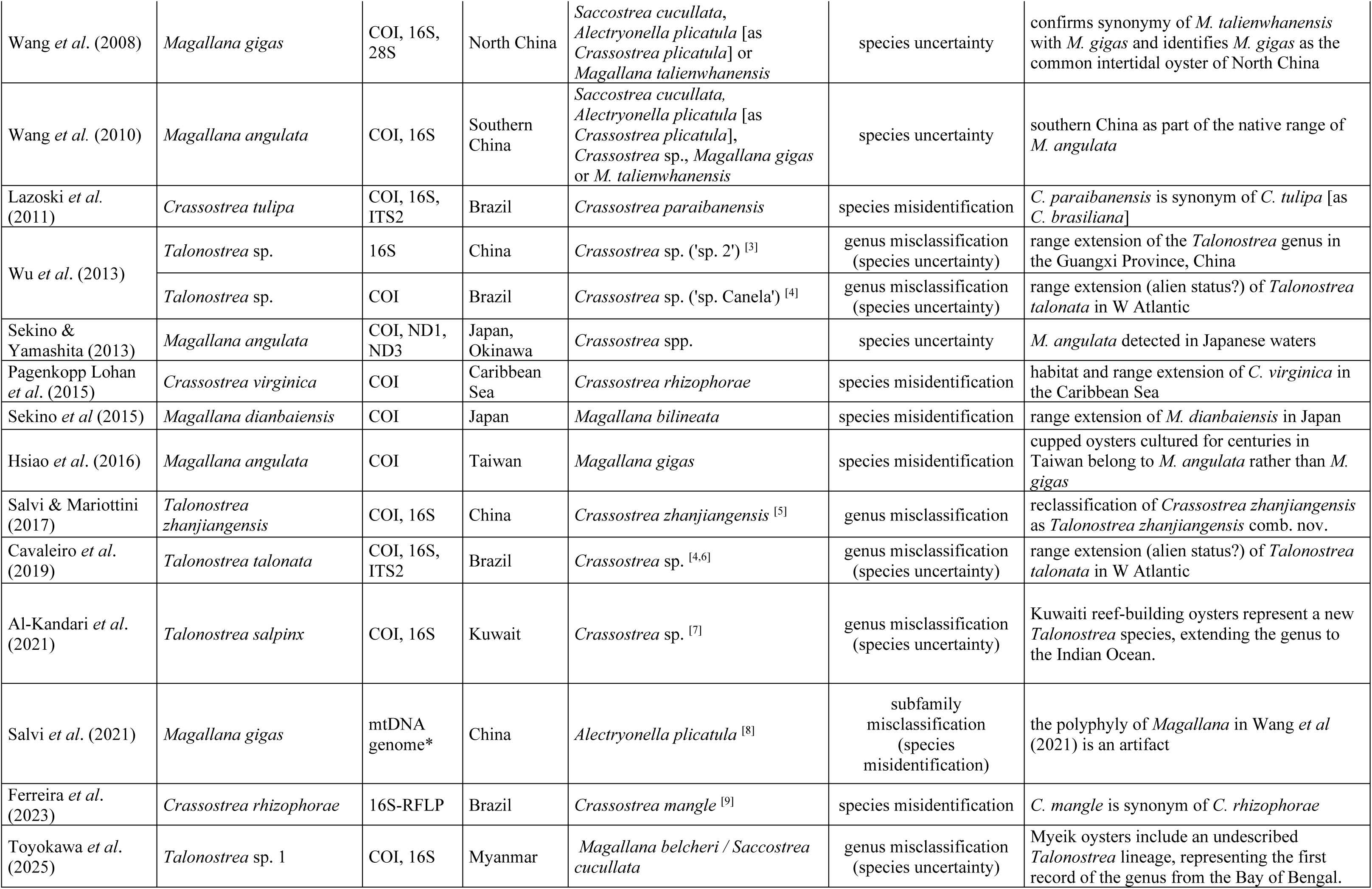
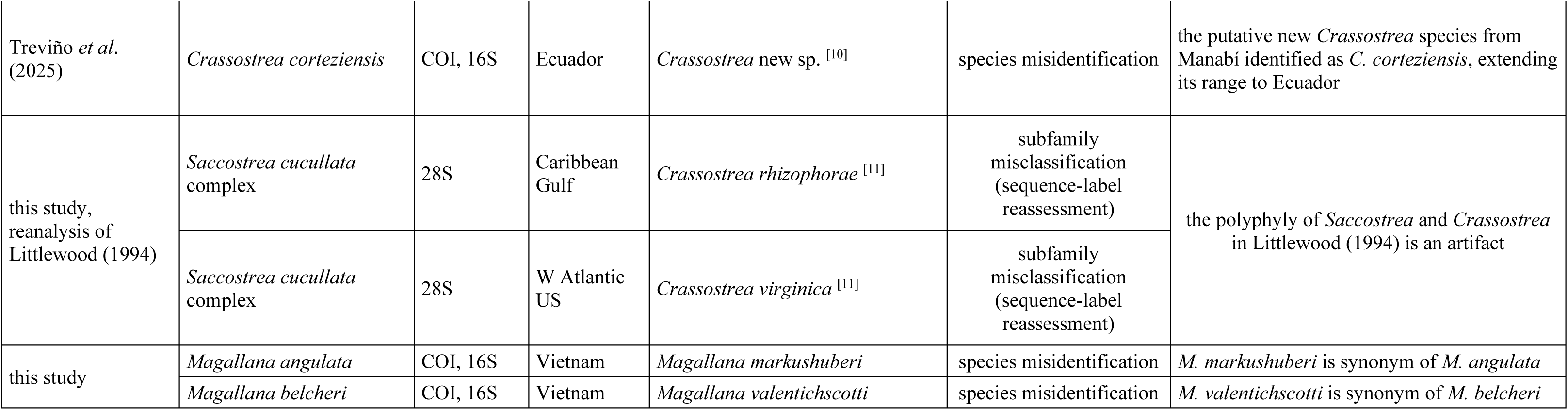
Molecular reassessments of morphologically identified cupped oysters (Crassostreinae). The table summarizes studies documenting misidentifications, species uncertainties and misclassifications at different taxonomic levels based on molecular reassessment of morphologically identified or historically assigned specimens. Taxonomic names follow MolluscaBase eds. (2026a). For each study, the table reports the reference, molecular markers used, geographic origin of the analysed specimens, original morphological or historical identification, molecular identification, taxonomic level of the reassessment, and implications for systematics and biogeography. The reported taxonomic level refers to the direct molecular reassessment of the analysed material; historical names listed in the morphological-identification column do not by themselves imply genus- or subfamily-level misclassification. When the original morphological identification was made in a previous study, the corresponding reference is provided in the ‘Morphological identification’ column as follows: [1] Yu *et al*. (2003); [2] Pie *et al*. (2006); [3] Liu *et al*. (2011); [4] Varela *et al*. (2007); [5] Wu *et al*. (2013); [6] Galvão *et al*. (2013); [7] Al-Kandari *et al*. (2020); [8] Wang *et al*. (2021); [9] Amaral & Simone (2014); [10] Lodeiros *et al*. (2020); [11] Littlewood (1994).

The reassessment entries involved representatives of all three crassostreine genera, including five species of *Crassostrea*, eight of *Magallana*, and five of *Talonostrea*. Among these cases, molecular reassessment led to at least seven synonymizations and four cases in which overlooked or cryptic species-level diversity was resolved or recognized. These cases were reported from a wide geographic range, particularly Brazil and East and Southeast Asia, and were inferred mainly from COI- and 16S-based datasets.

In four cases, taxonomic discordance had direct consequences for phylogenetic inference, generating artefactual relationships such as spurious sister-group affinities or apparent polyphyly. In at least eight cases, molecular reassessment also had clear biogeographic implications, including confirmed occurrences outside the previously accepted range, range extensions, or recognition of newly documented regional records.

### Curated molecular phylogenetic framework for Crassostreinae

The curated molecular phylogenetic framework comprised 78 representative COI/16S entries (Table S2). All entries included both mitochondrial markers. A single voucher or isolate identifier linking the COI and 16S records was available for 69 entries (88.5%). Nine entries (11.5%) were linked to type-series material, including three holotype and six paratype records. Original GenBank labels were retained in Table S2 to preserve traceability between sequence records and their published annotations.

The framework represented 20 accepted species-level taxa and one additional taxon-inquirendum lineage. Relative to the current list (MolluscaBase eds. 2026a), this corresponds to 20 of the 23 accepted extant species currently listed for the three crassostreine genera (87.0%): five of seven *Crassostrea* species (71.4%), 12 of 13 *Magallana* species (92.3%) and all three *Talonostrea* species (100%). The only accepted species not represented were *C. aequatorialis*, *C. mangle* (but see the Discussion on the validity of this taxon) and *M. dactylena*. In addition, records with label “gryphoides” associated with the taxon inquirendum *M. cuttackensis* (MolluscaBase eds., 2026b) were retained in the phylogenetic framework because it represents an independent phylogenetic lineage in Sigwart *et al*. (2021), although it was not counted as an accepted species-level taxon. Records labelled *iredalei* and *madrasensis* were assigned to the current accepted taxon *M. bilineata*, following current synonymy, but their original labels were retained to document the nomenclatural and molecular structure of the *bilineata*–*iredalei*–*madrasensis* complex (Sigwart *et al*., 2021).

## Discussion

### Molecular evidence synonymizes two shell-based Vietnamese Magallana taxa

This study provides a direct molecular test of two recently described Vietnamese cupped-oyster species whose diagnoses were based primarily on shell morphology (Thach, 2018; Fig. 2). The results are unambiguous. Molecular analyses of COI and 16S sequences obtained from name-bearing and topotypic material of *Magallana markushuberi* and *M. valentichscotti* do not recover either taxon as an independent molecular lineage. Instead, sequence-similarity comparisons and phylogenetic analyses place *M. markushuberi* within *M. angulata* and *M. valentichscotti* within *M. belcheri*, with 100% sequence identity to the best-matching reference sequences of these species (Fig. 2; Tables 2, 3). These results support the treatment of *M. markushuberi* Thach, 2018 as a junior synonym of *M. angulata* (Lamarck, 1819), and *M. valentichscotti* Thach, 2018 as a junior synonym of *M. belcheri* (Sowerby, 1870).

The strength of this reassessment lies in the taxonomic source of the sequences. The analyses were based on material directly linked to the original names: holotype-associated tissues and specimens collected from the type localities by the author of the original descriptions. This is a stronger test than a routine molecular identification of unidentified oysters, because it evaluates whether the diagnostic shell features used to establish the names correspond to independently recognizable evolutionary lineages. In both cases they do not. The Vietnamese taxa therefore represent a direct example in which shell-based diagnosability fails as it does not translate into species-level molecular distinctiveness.

### Shell morphology, diagnostic reproducibility and molecular reassessments in Crassostreinae

The molecular assessment presented here reframes the shell traits used to diagnose the newly described Vietnamese taxa as intraspecific variation within *M. angulata* and *M. belcheri*. These cases are not isolated diagnostic failures, but part of a recurrent pattern in cupped oysters. The breadth of this pattern is captured by our review, which recovered 34 cases, based on 23 published studies and the present study, in which molecular evidence changed the taxonomic interpretation of morphologically identified or historically assigned crassostreine oysters (Table 4). These reassessments include species-level misidentifications or unresolved species identities later clarified by molecular data (n = 25), as well as generic misplacements (n = 6) and subfamily-level misclassifications (n = 3). Taken together, these cases point to a broader problem of diagnostic transferability: shell-based characters may fail in different directions and at multiple taxonomic levels.

One recurring outcome is over-splitting, in which divergent shell morphologies or local morphotypes are interpreted as species-level differences but later fall within genetically traced variation of already recognized species. The Vietnamese taxa synonymized here fit this pattern. Similar outcomes have been reported in other Asian cupped oysters, where long-standing uncertainty surrounding common oysters referred to as the “folded oyster” in northern China and the “monk-hat” oyster in southern China involved names such as *Saccostrea cucullata*, *Alectryonella plicatula*, *M. gigas*, *M. angulata, M. rivularis* and *M. talienwhanensis*, but molecular evidence showed that much of this phenotypic and nomenclatural diversity corresponds to *M. gigas* in northern China and *M. angulata* in southern China, Okinawa and Taiwan (Wang *et al*., 2008; Sekino & Yamashita, 2013; Hsiao *et al*., 2016). Comparable shell-based over-splitting has also been documented in Western Atlantic *Crassostrea*, including the synonymies of *C. brasiliana* and *C. paraibanensis* with *C. tulipa*, and of *C. mangle* with *C. rhizophorae* (Ignacio *et al*., 2000; Lapègue *et al*., 2002; Varela *et al*., 2007; Lazoski *et al*., 2011; Ferreira *et al*., 2023) as well as the reassessment of the Manabí oyster from Ecuador, initially considered a putative new species but later assigned to *C. corteziensis* (Treviño *et al*., 2025).

The opposite error is also recurrent: similar shell phenotypes may mask independently evolving lineages, including both known species and previously unrecognized diversity. In Asia, oysters long treated as conspecific or uncertain forms within broadly recognized taxa were resolved as distinct species. The Pearl River Delta oyster, cultured for centuries and long identified as *M. gigas*, was described as the distinct species *M. hongkongensis* (Lam & Morton, 2003), while the common Jinjiang oyster historically treated as *M. rivularis* was resolved into two species, *M. ariakensis* and *M. hongkongensis* (Wang *et al*., 2004). Molecular reassessment by Reece *et al*. (2008) further showed that oysters collected as *M. ariakensis* or *M. rivularis* from different Asian localities actually represented several sympatric species, including *M. belcheri*, *M. gigas*, *M. cuttackensis*, *M. hongkongensis* and *M. sikamea*. Similar species-level reassessments have changed regional or biogeographic interpretation, as in Taiwan, where oysters long treated as *M. gigas* were shown to belong to *M. angulata*, and in the Caribbean, where material identified as *C. rhizophorae* was resolved as *C. virginica* (Pagenkopp Lohan *et al*., 2015; Hsiao *et al*., 2016). These cases show that shell similarity can conceal diversity or distort species distributions just as shell difference can exaggerate taxonomic separation.

The lack of transferable shell diagnoses also extends beyond species-level taxonomy. Several molecular reassessments have changed generic placement, and in some cases even subfamily-level interpretation. Multiple studies have revealed or clarified distinct *Talonostrea* lineages from material originally identified as *Crassostrea* or unidentified crassostreines, with consequences for the diversity and distribution of the genus in China, Brazil, Kuwait and Myanmar (Wu *et al*., 2013; Salvi & Mariottini, 2017; Cavaleiro *et al*., 2019; Al-Kandari *et al*., 2021; Toyokawa *et al*., 2025). Most strikingly, shell-based misidentification may persist even at the subfamily level, where molecular divergence is deep and assignments should in principle be unambiguous. Specimens or sequences attributed to the Ostreinae *Alectryonella plicatula* have repeatedly been resolved as *Magallana gigas or M. angulata* (Wang *et al*., 2008; Salvi *et al*., 2021), while sequences labelled as *Crassostrea rhizophorae* and *C. virginica* in Littlewood (1994) are here reassigned to the *Saccostrea cucullata* complex resolving an apparent subfamily-level non-monophyly (Littlewood, 1994) as a sequence-label artefact. Such cases also illustrate that unvalidated shell-based identifications can propagate into phylogenetic inference when sequence labels are treated as taxonomic evidence.

These molecular reassessments have therefore reshaped crassostreine systematics and biogeography by synonymizing nominal taxa, detecting overlooked species-level diversity, exposing artefactual phylogenetic relationships, and revealing range extensions or previously unrecognized regional occurrences. More broadly, they show that shell morphology remains essential for documenting phenotypic variation, but that shell-based diagnoses often lack the reproducibility and transferability required for reliable species identification and delimitation.

The biological basis of this limited diagnostic transferability is straightforward. Oyster shells are not fixed species-specific templates, but cemented and accretionary structures that grow in direct interaction with the local substrate and surrounding physical environment. Shell form is constrained by attachment surface, available space, crowding, hydrodynamic exposure, sedimentation, tidal regime and local physico-chemical conditions (Galtsoff, 1964; Harry, 1985; Seilacher *et al*., 1985; Quayle, 1988; Batista *et al*., 2008). This ecological sensitivity is precisely why oyster morphotypes have been used to infer substrate softness, sedimentation and bottom conditions in fossil assemblages, where shell form may record environmental setting more directly than evolutionary differentiation (Seilacher *et al*., 1985). In living oysters, the same principle makes shell morphology an informative record of habitat-mediated growth, but a labile basis for taxonomy. Morphological variation is biologically meaningful, but it may reflect ecophenotypic response, ontogenetic change, local adaptation or their interaction rather than species divergence (Batista *et al*., 2008; Raith *et al*., 2015; Guo *et al*., 2018; Treviño *et al*., 2025). The issue is therefore not whether morphology is useful for describing oyster diversity, but whether shell characters alone provide reproducible and transferable species diagnoses. Across Crassostreinae, and more broadly across Ostreidae, accumulated molecular evidence shows that this assumption is often unsafe (Lam & Morton, 2003; Wang *et al*., 2004, 2008; Reece *et al*., 2008; Lazoski *et al*., 2011; Liu *et al*., 2011; Sekino & Yamashita, 2013; Salvi *et al*., 2014, 2021, 2026b; Hsiao *et al*., 2016; Hamaguchi *et al*., 2017; Ferreira *et al*., 2023; McDougall *et al*., 2024).

### Shell-based splits and the risk of locality-locked taxonomy

The limited transferability of shell characters affects not only identification, but also the testability of taxonomic decisions. When shell-based names are introduced without taxonomically anchored molecular evidence, they create a taxonomic debt: subsequent studies must determine whether the proposed diagnostic phenotype corresponds to an independently recognizable lineage. This test becomes difficult to resolve when rejection of the name is made dependent on a narrow type-locality anchor.

This is the case of western Atlantic mangrove oysters. *Ostrea rhizophorae* was originally described from Carriacou, Grenada, in the Lesser Antilles, and Guilding’s account already emphasized extensive variation in shell form and colour. Amaral & Simone (2014) compared material from this type locality with Brazilian mangrove oysters formerly assigned to *C. rhizophorae* and described the latter as *C. mangle*, based on shell and anatomical characters but without molecular data from either component. Ferreira *et al*. (2023) subsequently tested the Brazilian component of this split with an integrative dataset spanning the range attributed to *C. mangle* and including more than 1000 morphologically assessed and molecularly assigned specimens. They recovered only two native Atlantic American mangrove-oyster lineages, *C. tulipa* (= *C. gasar* sensu Ferreira *et al*., 2023; see Bouchet *et al*., 2024, for nomenclature) and a second lineage which they treated as *C. rhizophorae*. Crucially, this second lineage encompassed both *mangle*-like and *rhizophorae*-like shell and accessory-heart states, collapsing the diagnostic contrast on which the split was based. This result is also consistent with the available Lesser Antillean molecular evidence, in which a 16S haplotype attributed to *C. rhizophorae* from Martinique is shared with Brazilian material rather than indicating a distinct Caribbean lineage (Lapègue *et al*., 2002; Ferreira *et al*., 2023).

The subsequent revalidation of *C. mangle* by Simone (2024) illustrates the risk of locality-locked taxonomy. In that framework, *C. mangle* is maintained not because it has been shown to represent an independent lineage, but because the exact Carriacou type-locality anchor of *C. rhizophorae* in Grenada has not been molecularly assessed. Yet the original split itself provided no molecular evidence from that anchor, and the diagnostic morphology proposed for *C. mangle* has already collapsed across genetically traced Brazilian material linked to the available Lesser Antillean sequence. Thus, the split of *C. rhizophorae* into a Caribbean *C. rhizophorae* and a Brazilian *C. mangle* lacks both reproducible morphological support and positive molecular evidence for independent lineages. In this context, the absence of sequences from the restricted type-locality anchor does not justify preserving *C. mangle* as a distinct species once the available integrative evidence supports its treatment as a junior synonym of *C. rhizophorae* (Ferreira *et al*., 2023).

Avoiding this form of locality-locked taxonomy requires molecular evidence to be integrated when shell-based species hypotheses are proposed or reassessed, and to be evaluated against a comparative molecular framework. grounded in current taxonomy and reliable sequence labelling.

### Curated molecular frameworks and unverified sequence labels

The curated molecular framework assembled here was designed to provide such a comparative context. It includes 78 paired COI/16S entries representing 20 of the 23 currently accepted extant crassostreine species (87.0%), with coverage of 5/7 *Crassostrea*, 12/13 *Magallana* and 3/3 *Talonostrea* species. Most paired entries were traceable to the same source specimen (voucher or isolate, 88.5%), and nine entries were derived from type-series material. This provides a non-redundant, nomenclaturally curated comparator for rapid phylogenetic testing of putative new species or unidentified crassostreine material.

Dense comparison against public sequence databases, including BLAST searches, remains useful to detect close matches, high-identity records, local sequences and informative outliers. However, database matches return sequence annotations, not taxonomic decisions. This limitation was documented in an earlier molecular assessment of Mediterranean alien oysters, which exposed inconsistencies in GenBank identifications and highlighted the need for taxonomically validated barcode references (Crocetta *et al*., 2015). Many GenBank labels of oyster’s sequence derive from shell-based identifications, those labels can become reference sequences, and later identifications may appear molecularly supported while still resting on unverified taxonomy. Salvi et al. (2021) illustrated the scale of this problem by showing that even a complete mitochondrial genome published as *Alectryonella plicatula* (Ostreinae) was actually derived from *Magallana gigas* (Crassostreinae), a misidentification spanning two distinct subfamilies, and by stressing that molecular records themselves require taxonomic validation through barcode comparison, phylogenetic placement and reliable vouchers.

In this respect, the framework developed here functions as a preliminary phylogenetic identification step within an integrative-taxonomy workflow based on barcode markers, COI and 16S. These markers provide a rapid phylogenetic assignment of putative new taxa to named crassostreine lineages, provided that those reference lineages are taxonomically validated. This use rests on a core premise of DNA barcoding: species assignment requires both an informative marker and a comprehensive database built from specimens reliably identified within a well-resolved taxonomic framework (Hebert *et al*., 2003; Ratnasingham & Hebert, 2007; Salvi *et al*., 2020). The apparent COI ambiguity in some cupped oysters exposed by Sigwart *et al*. (2021) is better interpreted in this light: it is confined to nomenclaturally unstable cases, especially the *M. bilineata* synonyms *M. madrasensis* and *M. iredalei*, and the “gryphoides”/cuttackensis problem, which account for only a limited fraction of *Magallana* sequence records. Outside these uncertain taxa, the COI network of Sigwart *et al*. (2021) was informative enough to reassign or flag misidentified and mislabelled GenBank records. More broadly, COI and 16S have repeatedly recovered species-level oyster lineages and supported reliable identifications when interpreted against curated or taxonomically controlled references (Liu *et al*., 2011; Hsiao *et al*., 2016; Hamaguchi *et al*., 2017; Hu *et al*., 2019; Salvi *et al*., 2021; see also Salvi *et al*., 2020). Thus, the curated framework developed here provides a reproducible first test of whether shell-based species hypotheses fall within, or outside, validated molecular diversity of cupped oysters.

### Implications for oyster taxonomy

Although this study focuses on Crassostreinae, the limitations of shell-based taxonomy extend across Ostreidae, especially within Saccostreinae and Ostreinae, where molecular evidence has uncovered cryptic diversity (Salvi *et al*., 2022a; McDougall *et al*., 2024), resolved synonymies (Garzia *et al*., 2026), revised generic classifications (Salvi *et al*., 2014, 2026b; Salvi & Mariottini, 2017), and clarified species distributions and invasion histories (Hamaguchi *et al*., 2017; Oliver *et al*., 2025; Delcour *et al*., 2025; Salvi *et al*., 2026a). The practical implication is that new oyster species hypotheses should be traceable and molecularly testable: sequences should be linked whenever possible to name-bearing, paratype or topotypic material, reported with explicit source-ranking information such as GenSeq (Chakrabarty *et al*., 2013), and interpreted through both dense database searches and curated phylogenetic frameworks.

Morphology remains essential for documenting oyster phenotypes, comparing specimens, recognizing variation and linking living taxa to historical material. However, shell diagnoses should be treated as hypotheses of diagnosability whose performance can be tested against independent evidence. By combining holotype-associated and topotypic sequencing with a curated comparative framework, this study shows that *M. markushuberi* and *M. valentichscotti* are not independent evolutionary lineages, but junior synonyms of *M. angulata* and *M. belcheri*, respectively. More broadly, it supports an evidence-based standard in which shell-based species names are retained as independent taxa only when their diagnostic basis is reproducible, traceable and consistent with molecular lineage evidence.

---

**Table S1.** nBLAST results using as query sequences the COI barcoding fragment and the 16S of holotype and topotype specimens of *Magallana valentichscotti* and *M. markushuberi*.

| **Query sequence: COI sequence (650 base pairs) of *Magallana markushuberi* (holotype)** |  |  |  |  |  |
| **Accession** | **Organism** | **% Pairwise Identity** | **Query coverage** | **Sequence lenght** | **Grade** |
|---|---|---|---|---|---|
| LC383462 | *Crassostrea angulata* | 100.00% | 100.00% | 650 | 100.00% |
| KP216776 | *Crassostrea angulata* | 100.00% | 100.00% | 650 | 100.00% |
| NC_012648 | *Crassostrea angulata* | 99.80% | 100.00% | 650 | 99.90% |
| LC383458 | *Crassostrea angulata* | 99.80% | 100.00% | 650 | 99.90% |
| KP216771 | *Crassostrea angulata* | 99.80% | 100.00% | 650 | 99.90% |
| EU672832 | *Crassostrea angulata* | 99.80% | 100.00% | 650 | 99.90% |
| EU007507 | *Crassostrea gigas* | 99.80% | 99.69% | 648 | 99.80% |
| AB904880 | *Crassostrea angulata* | 99.80% | 98.77% | 642 | 99.30% |
| AB904890 | *Crassostrea angulata* | 99.80% | 98.62% | 641 | 99.20% |
| LC383464 | *Crassostrea angulata* | 99.70% | 100.00% | 650 | 99.80% |
| KP216788 | *Crassostrea angulata* | 99.70% | 100.00% | 650 | 99.80% |
| KP216783 | *Crassostrea angulata* | 99.70% | 100.00% | 650 | 99.80% |
| KP216781 | *Crassostrea angulata* | 99.70% | 100.00% | 650 | 99.80% |
| KP216778 | *Crassostrea angulata* | 99.70% | 100.00% | 650 | 99.80% |
| KU947183 | *Crassostrea angulata* | 99.70% | 99.69% | 648 | 99.70% |
| KU947181 | *Crassostrea angulata* | 99.70% | 99.69% | 648 | 99.70% |
| KP216792 | *Crassostrea angulata* | 99.50% | 100.00% | 650 | 99.80% |
| KP216791 | *Crassostrea angulata* | 99.50% | 100.00% | 650 | 99.80% |
| KP216769 | *Crassostrea angulata* | 99.50% | 100.00% | 650 | 99.80% |
| KC170323 | *Crassostrea angulata* | 99.50% | 100.00% | 650 | 99.80% |
| FJ841965 | *Crassostrea angulata* | 99.50% | 100.00% | 650 | 99.80% |
| **Query sequence: 16S sequence (437 base pairs) of *Magallana markushuberi* (holotype)** |  |  |  |  |  |
| **Accession** | **Organism** | **% Pairwise Identity** | **Query coverage** | **Sequence lenght** | **Grade** |
| MH997922 | *Crassostrea angulata* | 100.00% | 100.00% | 437 | 100.00% |
| KY446769 | *Crassostrea angulata* | 100.00% | 100.00% | 437 | 100.00% |
| KY081322 | *Crassostrea angulata* | 100.00% | 98.17% | 429 | 99.10% |
| KX345694 | *Crassostrea angulata* | 100.00% | 99.54% | 435 | 99.80% |
| KJ855249 | *Crassostrea angulata* | 100.00% | 100.00% | 437 | 100.00% |
| KJ855248 | *Crassostrea angulata* | 100.00% | 100.00% | 437 | 100.00% |
| KJ855247 | *Crassostrea angulata* | 100.00% | 100.00% | 437 | 100.00% |
| KJ855246 | *Crassostrea angulata* | 100.00% | 100.00% | 437 | 100.00% |
| KC847117 | *Crassostrea angulata* | 100.00% | 100.00% | 437 | 100.00% |
| KC170322 | *Crassostrea angulata* | 100.00% | 100.00% | 437 | 100.00% |
| HQ660965 | *Crassostrea angulata* | 100.00% | 99.54% | 435 | 99.80% |
| FJ841965 | *Crassostrea angulata* | 100.00% | 100.00% | 437 | 100.00% |
| NC_012648 | *Crassostrea angulata* | 99.80% | 100.00% | 437 | 99.90% |
| EU672832 | *Crassostrea angulata* | 99.80% | 100.00% | 437 | 99.90% |
| HQ660967 | *Crassostrea angulata* | 99.80% | 99.54% | 435 | 99.70% |
| **Query sequence: COI sequence (650 base pairs) of *Magallana valentichscotti* (voucher OS501)** |  |  |  |  |  |
| **Accession** | **Organism** | **% Pairwise Identity** | **Query coverage** | **Sequence lenght** | **Grade** |
| MW349636 | *Crassostrea belcheri* | 100.00% | 90.92% | 591 | 95.50% |
| GU591436 | *Crassostrea belcheri* | 100.00% | 89.38% | 581 | 94.70% |
| FJ262985 | *Crassostrea gryphoides* | 100.00% | 96.00% | 624 | 98.00% |
| MH051332 | *Crassostrea belcheri* | 99.80% | 100.00% | 650 | 99.90% |
| GU591467 | *Crassostrea belcheri* | 99.80% | 89.38% | 581 | 94.60% |
| GU591460 | *Crassostrea belcheri* | 99.80% | 89.38% | 581 | 94.60% |
| GU591451 | *Crassostrea belcheri* | 99.80% | 89.38% | 581 | 94.60% |
| GU591439 | *Crassostrea belcheri* | 99.80% | 89.38% | 581 | 94.60% |
| GU591438 | *Crassostrea belcheri* | 99.80% | 89.38% | 581 | 94.60% |
| EU007472 | *Crassostrea belcheri* | 99.70% | 99.69% | 648 | 99.70% |
| EU007466 | *Crassostrea belcheri* | 99.70% | 99.69% | 648 | 99.70% |
| AY160755 | *Crassostrea belcheri* | 99.70% | 96.77% | 629 | 98.20% |
| MZ686552 | *Crassostrea belcheri* | 99.70% | 94.31% | 613 | 97.00% |
| MW349638 | *Crassostrea belcheri* | 99.70% | 90.92% | 591 | 95.30% |
| MW349637 | *Crassostrea belcheri* | 99.70% | 90.92% | 591 | 95.30% |
| MW349635 | *Crassostrea belcheri* | 99.70% | 90.92% | 591 | 95.30% |
| GU591464 | *Crassostrea belcheri* | 99.70% | 89.38% | 581 | 94.50% |
| GU591461 | *Crassostrea belcheri* | 99.70% | 89.38% | 581 | 94.50% |
| GU591455 | *Crassostrea belcheri* | 99.70% | 89.38% | 581 | 94.50% |
| GU591453 | *Crassostrea belcheri* | 99.70% | 89.38% | 581 | 94.50% |
| GU591452 | *Crassostrea belcheri* | 99.70% | 89.38% | 581 | 94.50% |
| GU591441 | *Crassostrea belcheri* | 99.70% | 89.38% | 581 | 94.50% |
| GU591437 | *Crassostrea belcheri* | 99.70% | 89.38% | 581 | 94.50% |
| MN119652 | *Magallana nippona* | 99.60% | 100.00% | 650 | 99.80% |
| FJ262983 | *Magallana cuttackensis* | 99.50% | 100.00% | 650 | 99.80% |
| EU007473 | *Crassostrea belcheri* | 99.50% | 99.69% | 648 | 99.60% |
| EU007469 | *Crassostrea belcheri* | 99.50% | 99.69% | 648 | 99.60% |
| EU007468 | *Crassostrea belcheri* | 99.50% | 99.69% | 648 | 99.60% |
| EU007467 | *Crassostrea belcheri* | 99.50% | 99.69% | 648 | 99.60% |
| KX961671 | *Crassostrea belcheri* | 99.50% | 97.08% | 631 | 98.30% |
| MZ686551 | *Crassostrea belcheri* | 99.50% | 94.31% | 613 | 96.90% |
| KX961668 | *Crassostrea belcheri* | 99.50% | 93.23% | 606 | 96.40% |
| MW349639 | *Crassostrea belcheri* | 99.50% | 90.92% | 591 | 95.20% |
| GU591465 | *Crassostrea belcheri* | 99.50% | 89.38% | 581 | 94.40% |
| GU591463 | *Crassostrea belcheri* | 99.50% | 89.38% | 581 | 94.40% |
| GU591462 | *Crassostrea belcheri* | 99.50% | 89.38% | 581 | 94.40% |
| GU591459 | *Crassostrea belcheri* | 99.50% | 89.38% | 581 | 94.40% |
| GU591458 | *Crassostrea belcheri* | 99.50% | 89.38% | 581 | 94.40% |
| GU591457 | *Crassostrea belcheri* | 99.50% | 89.38% | 581 | 94.40% |
| GU591454 | *Crassostrea belcheri* | 99.50% | 89.38% | 581 | 94.40% |
| GU591449 | *Crassostrea belcheri* | 99.50% | 89.38% | 581 | 94.40% |
| GU591448 | *Crassostrea belcheri* | 99.50% | 89.38% | 581 | 94.40% |
| **Query sequence: 16S sequence (437 base pairs) of *Magallana valentichscotti* (voucher OS502 )** |  |  |  |  |  |
| **Accession** | **Organism** | **% Pairwise Identity** | **Query coverage** | **Sequence lenght** | **Grade** |
| MW354039 | *Crassostrea belcheri* | 100.00% | 99.54% | 435 | 99.80% |
| MH051332 | *Crassostrea belcheri* | 100.00% | 100.00% | 437 | 100.00% |
| KX961679 | *Crassostrea belcheri* | 99.80% | 100.00% | 437 | 99.90% |
| KX961674 | *Crassostrea belcheri* | 99.80% | 100.00% | 437 | 99.90% |
| MW354042 | *Crassostrea belcheri* | 99.80% | 99.54% | 435 | 99.70% |
| MW354041 | *Crassostrea belcheri* | 99.80% | 99.54% | 435 | 99.70% |
| MW354040 | *Crassostrea belcheri* | 99.80% | 99.54% | 435 | 99.70% |
| MW354038 | *Crassostrea belcheri* | 99.80% | 99.54% | 435 | 99.70% |
| AY160759 | *Crassostrea belcheri* | 99.80% | 99.54% | 435 | 99.70% |
| AY160758 | *Crassostrea belcheri* | 99.50% | 99.54% | 435 | 99.50% |

**Table S2.**
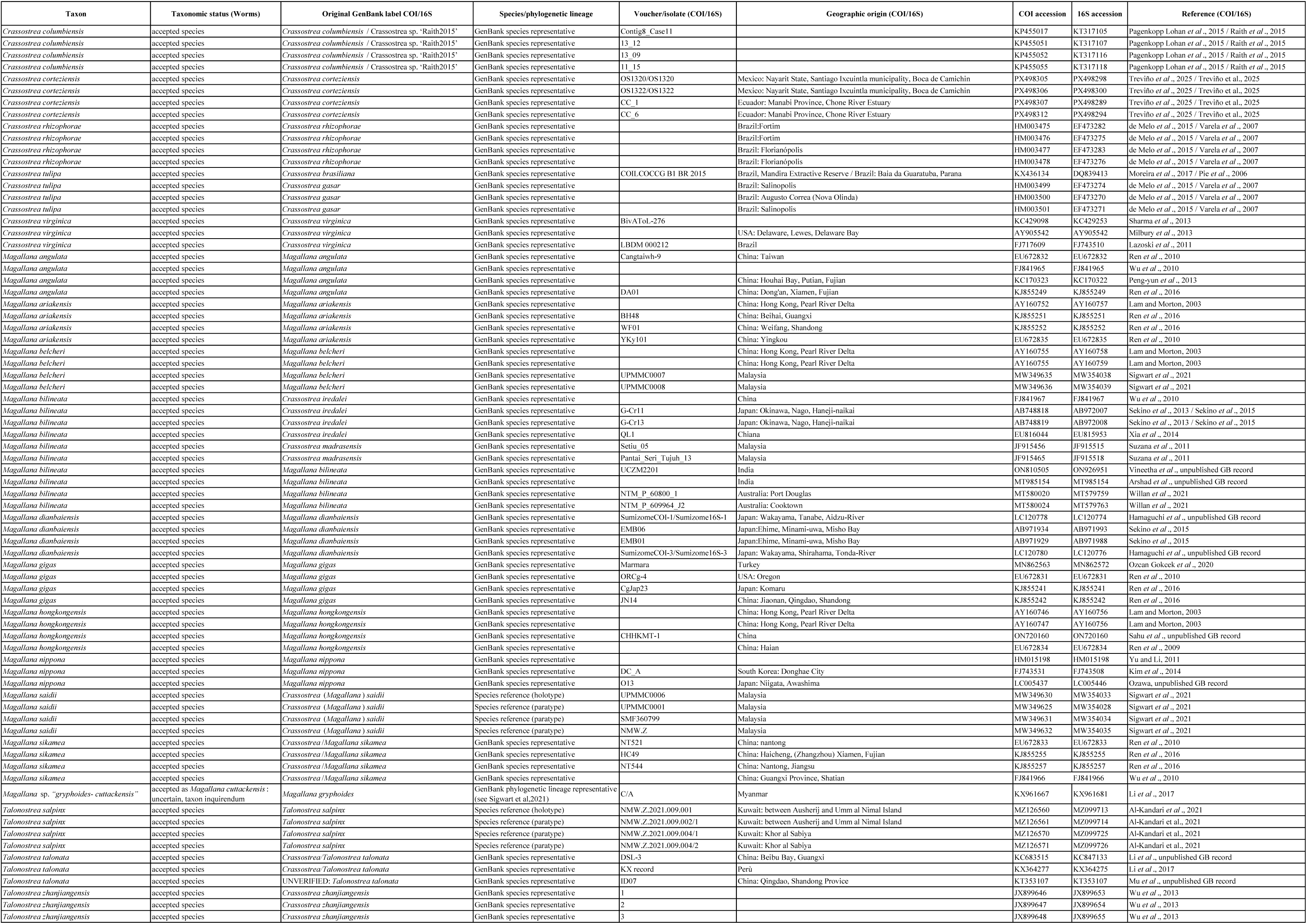
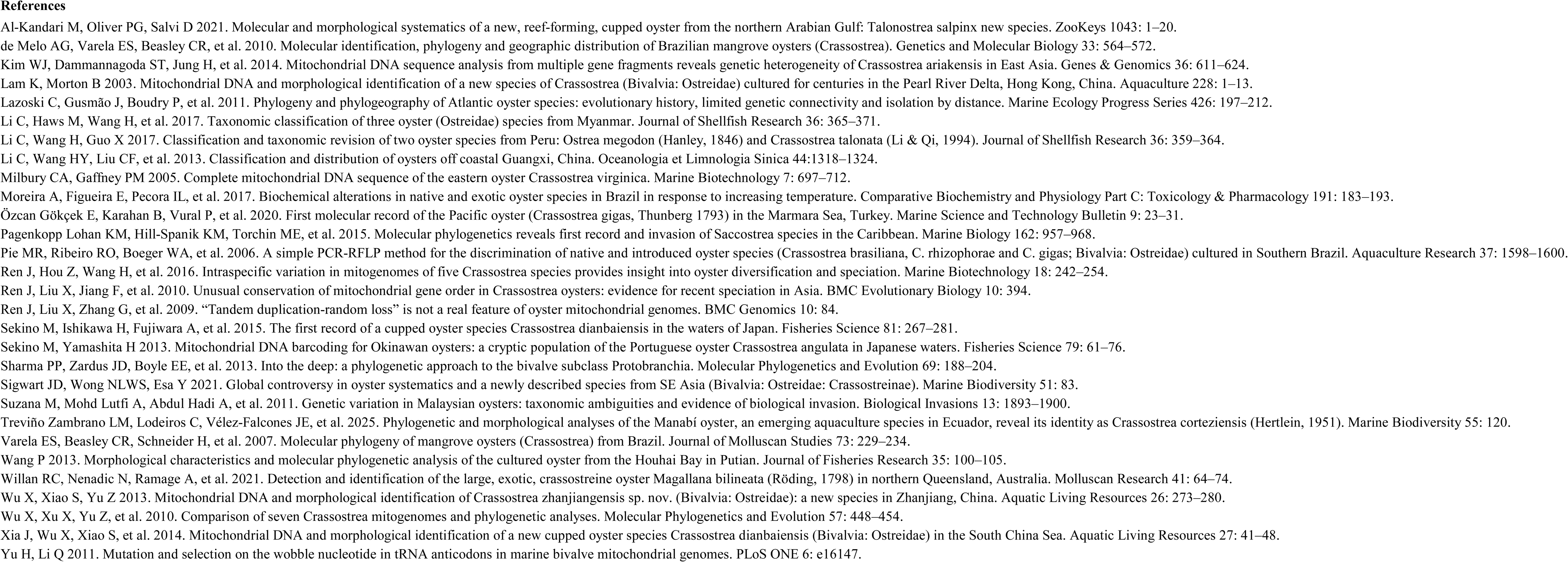
Curated molecular phylogenetic framework of Crassostreinae. Representative COI and 16S rRNA sequences were selected from GenBank for accepted crassostreine species-level taxa according to MolluscaBase eds. (2026a). For each entry, the table reports the accepted taxon name, current taxonomic status, original GenBank label, phylogenetic lineage represented, voucher or isolate identifier, geographic origin, GenBank accession numbers for COI and 16S, and the corresponding reference. Entries marked as “Species reference” correspond to type-series or otherwise taxonomically anchored material.

| **Taxon** | **Taxonomic status (Worms)** | **Original GenBank label COI/16S** | **Species/phylogenetic lineage** | **Voucher/isolate (COI/16S)** | **Geographic origin (COI/16S)** | **COI accession** | **16S accession** | **Reference (COI/16S)** |
|---|---|---|---|---|---|---|---|---|
| *Crassostrea columbiensis* | accepted species | *Crassostrea columbiensis* / Crassostrea sp. ‘Raith2015’ | GenBank species representative | Contig8_Case11 |  | KP455017 | KT317105 | Pagenkopp Lohan *et al* ., 2015 / Raith *et al* ., 2015 |
| *Crassostrea columbiensis* | accepted species | *Crassostrea columbiensis* / Crassostrea sp. ‘Raith2015’ | GenBank species representative | 13_12 |  | KP455051 | KT317107 | Pagenkopp Lohan *et al* ., 2015 / Raith *et al* ., 2015 |
| *Crassostrea columbiensis* | accepted species | *Crassostrea columbiensis* / Crassostrea sp. ‘Raith2015’ | GenBank species representative | 13_09 |  | KP455052 | KT317116 | Pagenkopp Lohan *et al* ., 2015 / Raith *et al* ., 2015 |
| *Crassostrea columbiensis* | accepted species | *Crassostrea columbiensis* / Crassostrea sp. ‘Raith2015’ | GenBank species representative | 11_15 |  | KP455055 | KT317118 | Pagenkopp Lohan *et al* ., 2015 / Raith *et al* ., 2015 |
| *Crassostrea corteziensis* | accepted species | *Crassostrea corteziensis* | GenBank species representative | OS1320/OS1320 | Mexico: Nayarit State, Santiago Ixcuintla municipality, Boca de Camichin | PX498305 | PX498298 | Treviño *et al* ., 2025 / Treviño et al., 2025 |
| *Crassostrea corteziensis* | accepted species | *Crassostrea corteziensis* | GenBank species representative | OS1322/OS1322 | Mexico: Nayarit State, Santiago Ixcuintla municipality, Boca de Camichin | PX498306 | PX498300 | Treviño *et al* ., 2025 / Treviño et al., 2025 |
| *Crassostrea corteziensis* | accepted species | *Crassostrea corteziensis* | GenBank species representative | CC_1 | Ecuador: Manabi Province, Chone River Estuary | PX498307 | PX498289 | Treviño *et al* ., 2025 / Treviño et al., 2025 |
| *Crassostrea corteziensis* | accepted species | *Crassostrea corteziensis* | GenBank species representative | CC_6 | Ecuador: Manabi Province, Chone River Estuary | PX498312 | PX498294 | Treviño *et al* ., 2025 / Treviño et al., 2025 |
| *Crassostrea rhizophorae* | accepted species | *Crassostrea rhizophorae* | GenBank species representative |  | Brazil:Fortim | HM003475 | EF473282 | de Melo *et al* ., 2015 / Varela *et al* ., 2007 |
| *Crassostrea rhizophorae* | accepted species | *Crassostrea rhizophorae* | GenBank species representative |  | Brazil:Fortim | HM003476 | EF473275 | de Melo *et al* ., 2015 / Varela *et al* ., 2007 |
| *Crassostrea rhizophorae* | accepted species | *Crassostrea rhizophorae* | GenBank species representative |  | Brazil: Florianópolis | HM003477 | EF473283 | de Melo *et al* ., 2015 / Varela *et al* ., 2007 |
| *Crassostrea rhizophorae* | accepted species | *Crassostrea rhizophorae* | GenBank species representative |  | Brazil: Florianópolis | HM003478 | EF473276 | de Melo *et al* ., 2015 / Varela *et al* ., 2007 |
| *Crassostrea tulipa* | accepted species | *Crassostrea brasiliana* | GenBank species representative | COILCOCCG B1 BR 2015 | Brazil, Mandira Extractive Reserve / Brazil: Baia da Guaratuba, Parana | KX436134 | DQ839413 | Moreira *et al* ., 2017 / Pie *et al* ., 2006 |
| *Crassostrea tulipa* | accepted species | *Crassostrea gasar* | GenBank species representative |  | Brazil: Salinopolis | HM003499 | EF473274 | de Melo *et al* ., 2015 / Varela *et al* ., 2007 |
| *Crassostrea tulipa* | accepted species | *Crassostrea gasar* | GenBank species representative |  | Brazil: Augusto Correa (Nova Olinda) | HM003500 | EF473270 | de Melo *et al* ., 2015 / Varela *et al* ., 2007 |
| *Crassostrea tulipa* | accepted species | *Crassostrea gasar* | GenBank species representative |  | Brazil: Salinopolis | HM003501 | EF473271 | de Melo *et al* ., 2015 / Varela *et al* ., 2007 |
| *Crassostrea virginica* | accepted species | *Crassostrea virginica* | GenBank species representative | BivAToL-276 |  | KC429098 | KC429253 | Sharma *et al* ., 2013 |
| *Crassostrea virginica* | accepted species | *Crassostrea virginica* | GenBank species representative |  | USA: Delaware, Lewes, Delaware Bay | AY905542 | AY905542 | Milbury *et al* ., 2013 |
| *Crassostrea virginica* | accepted species | *Crassostrea virginica* | GenBank species representative | LBDM 000212 | Brazil | FJ717609 | FJ743510 | Lazoski *et al* ., 2011 |
| *Magallana angulata* | accepted species | *Magallana angulata* | GenBank species representative | Cangtaiwh-9 | China: Taiwan | EU672832 | EU672832 | Ren *et al* ., 2010 |
| *Magallana angulata* | accepted species | *Magallana angulata* | GenBank species representative |  |  | FJ841965 | FJ841965 | Wu *et al* ., 2010 |
| *Magallana angulata* | accepted species | *Magallana angulata* | GenBank species representative |  | China: Houhai Bay, Putian, Fujian | KC170323 | KC170322 | Peng-yun *et al* ., 2013 |
| *Magallana angulata* | accepted species | *Magallana angulata* | GenBank species representative | DA01 | China: Dong'an, Xiamen, Fujian | KJ855249 | KJ855249 | Ren *et al* ., 2016 |
| *Magallana ariakensis* | accepted species | *Magallana ariakensis* | GenBank species representative |  | China: Hong Kong, Pearl River Delta | AY160752 | AY160757 | Lam and Morton, 2003 |
| *Magallana ariakensis* | accepted species | *Magallana ariakensis* | GenBank species representative | BH48 | China: Beihai, Guangxi | KJ855251 | KJ855251 | Ren *et al* ., 2016 |
| *Magallana ariakensis* | accepted species | *Magallana ariakensis* | GenBank species representative | WF01 | China: Weifang, Shandong | KJ855252 | KJ855252 | Ren *et al* ., 2016 |
| *Magallana ariakensis* | accepted species | *Magallana ariakensis* | GenBank species representative | YKy101 | China: Yingkou | EU672835 | EU672835 | Ren *et al* ., 2010 |
| *Magallana belcheri* | accepted species | *Magallana belcheri* | GenBank species representative |  | China: Hong Kong, Pearl River Delta | AY160755 | AY160758 | Lam and Morton, 2003 |
| *Magallana belcheri* | accepted species | *Magallana belcheri* | GenBank species representative |  | China: Hong Kong, Pearl River Delta | AY160755 | AY160759 | Lam and Morton, 2003 |
| *Magallana belcheri* | accepted species | *Magallana belcheri* | GenBank species representative | UPMMC0007 | Malaysia | MW349635 | MW354038 | Sigwart *et al* ., 2021 |
| *Magallana belcheri* | accepted species | *Magallana belcheri* | GenBank species representative | UPMMC0008 | Malaysia | MW349636 | MW354039 | Sigwart *et al* ., 2021 |
| *Magallana bilineata* | accepted species | *Crassostrea iredalei* | GenBank species representative |  | China | FJ841967 | FJ841967 | Wu *et al* ., 2010 |
| *Magallana bilineata* | accepted species | *Crassostrea iredalei* | GenBank species representative | G-Cr11 | Japan: Okinawa, Nago, Haneji-naikai | AB748818 | AB972007 | Sekino *et al* ., 2013 / Sekino *et al* ., 2015 |
| *Magallana bilineata* | accepted species | *Crassostrea iredalei* | GenBank species representative | G-Cr13 | Japan: Okinawa, Nago, Haneji-naikai | AB748819 | AB972008 | Sekino *et al* ., 2013 / Sekino *et al* ., 2015 |
| *Magallana bilineata* | accepted species | *Crassostrea iredalei* | GenBank species representative | QL1 | Chiana | EU816044 | EU815953 | Xia *et al* ., 2014 |
| *Magallana bilineata* | accepted species | *Crassostrea madrasensis* | GenBank species representative | Setiu_05 | Malaysia | JF915456 | JF915515 | Suzana *et al* ., 2011 |
| *Magallana bilineata* | accepted species | *Crassostrea madrasensis* | GenBank species representative | Pantai_Seri_Tujuh_13 | Malaysia | JF915465 | JF915518 | Suzana *et al* ., 2011 |
| *Magallana bilineata* | accepted species | *Magallana bilineata* | GenBank species representative | UCZM2201 | India | ON810505 | ON926951 | Vineetha *et al* ., unpublished GB record |
| *Magallana bilineata* | accepted species | *Magallana bilineata* | GenBank species representative |  | India | MT985154 | MT985154 | Arshad *et al* ., unpublished GB record |
| *Magallana bilineata* | accepted species | *Magallana bilineata* | GenBank species representative | NTM_P_60800_1 | Australia: Port Douglas | MT580020 | MT579759 | Willan *et al* ., 2021 |
| *Magallana bilineata* | accepted species | *Magallana bilineata* | GenBank species representative | NTM_P_609964_J2 | Australia: Cooktown | MT580024 | MT579763 | Willan *et al* ., 2021 |
| *Magallana dianbaiensis* | accepted species | *Magallana dianbaiensis* | GenBank species representative | SumizomeCOI-1/Sumizome16S-1 | Japan: Wakayama, Tanabe, Aidzu-River | LC120778 | LC120774 | Hamaguchi *et al* ., unpublished GB record |
| *Magallana dianbaiensis* | accepted species | *Magallana dianbaiensis* | GenBank species representative | EMB06 | Japan:Ehime, Minami-uwa, Misho Bay | AB971934 | AB971993 | Sekino *et al* ., 2015 |
| *Magallana dianbaiensis* | accepted species | *Magallana dianbaiensis* | GenBank species representative | EMB01 | Japan:Ehime, Minami-uwa, Misho Bay | AB971929 | AB971988 | Sekino *et al* ., 2015 |
| *Magallana dianbaiensis* | accepted species | *Magallana dianbaiensis* | GenBank species representative | SumizomeCOI-3/Sumizome16S-3 | Japan: Wakayama, Shirahama, Tonda-River | LC120780 | LC120776 | Hamaguchi *et al* ., unpublished GB record |
| *Magallana gigas* | accepted species | *Magallana gigas* | GenBank species representative | Marmara | Turkey | MN862563 | MN862572 | Ozcan Gokcek *et al* ., 2020 |
| *Magallana gigas* | accepted species | *Magallana gigas* | GenBank species representative | ORCg-4 | USA: Oregon | EU672831 | EU672831 | Ren *et al* ., 2010 |
| *Magallana gigas* | accepted species | *Magallana gigas* | GenBank species representative | CgJap23 | Japan: Komaru | KJ855241 | KJ855241 | Ren *et al* ., 2016 |
| *Magallana gigas* | accepted species | *Magallana gigas* | GenBank species representative | JN14 | China: Jiaonan, Qingdao, Shandong | KJ855242 | KJ855242 | Ren *et al* ., 2016 |
| *Magallana hongkongensis* | accepted species | *Magallana hongkongensis* | GenBank species representative |  | China: Hong Kong, Pearl River Delta | AY160746 | AY160756 | Lam and Morton, 2003 |
| *Magallana hongkongensis* | accepted species | *Magallana hongkongensis* | GenBank species representative |  | China: Hong Kong, Pearl River Delta | AY160747 | AY160756 | Lam and Morton, 2003 |
| *Magallana hongkongensis* | accepted species | *Magallana hongkongensis* | GenBank species representative | CHHKMT-1 | China | ON720160 | ON720160 | Sahu *et al* ., unpublished GB record |
| *Magallana hongkongensis* | accepted species | *Magallana hongkongensis* | GenBank species representative |  | China: Haian | EU672834 | EU672834 | Ren *et al* ., 2009 |
| *Magallana nippona* | accepted species | *Magallana nippona* | GenBank species representative |  |  | HM015198 | HM015198 | Yu and Li, 2011 |
| *Magallana nippona* | accepted species | *Magallana nippona* | GenBank species representative | DC_A | South Korea: Donghae City | FJ743531 | FJ743508 | Kim *et al* ., 2014 |
| *Magallana nippona* | accepted species | *Magallana nippona* | GenBank species representative | O13 | Japan: Niigata, Awashima | LC005437 | LC005446 | Ozawa, unpublished GB record |
| *Magallana saidii* | accepted species | *Crassostrea* (*Magallana* ) *saidii* | Species reference (holotype) | UPMMC0006 | Malaysia | MW349630 | MW354033 | Sigwart *et al* ., 2021 |
| *Magallana saidii* | accepted species | *Crassostrea* (*Magallana* ) *saidii* | Species reference (paratype) | UPMMC0001 | Malaysia | MW349625 | MW354028 | Sigwart *et al* ., 2021 |
| *Magallana saidii* | accepted species | *Crassostrea* (*Magallana* ) *saidii* | Species reference (paratype) | SMF360799 | Malaysia | MW349631 | MW354034 | Sigwart *et al* ., 2021 |
| *Magallana saidii* | accepted species | *Crassostrea* (*Magallana* ) *saidii* | Species reference (paratype) | NMW.Z | Malaysia | MW349632 | MW354035 | Sigwart *et al* ., 2021 |
| *Magallana sikamea* | accepted species | *Crassostrea* /*Magallana sikamea* | GenBank species representative | NT521 | China: nantong | EU672833 | EU672833 | Ren *et al* ., 2010 |
| *Magallana sikamea* | accepted species | *Crassostrea* /*Magallana sikamea* | GenBank species representative | HC49 | China: Haicheng, (Zhangzhou) Xiamen, Fujian | KJ855255 | KJ855255 | Ren *et al* ., 2016 |
| *Magallana sikamea* | accepted species | *Crassostrea* /*Magallana sikamea* | GenBank species representative | NT544 | China: Nantong, Jiangsu | KJ855257 | KJ855257 | Ren *et al* ., 2016 |
| *Magallana sikamea* | accepted species | *Crassostrea* /*Magallana sikamea* | GenBank species representative |  | China: Guangxi Province, Shatian | FJ841966 | FJ841966 | Wu *et al* ., 2010 |
| *Magallana* sp. *“gryphoides- cuttackensis”* | accepted as *Magallana cuttackensis* : uncertain, taxon inquirendum | *Magallana gryphoides* | GenBank phylogenetic lineage representative (see Sigwart et al,2021) | C/A | Myanmar | KX961667 | KX961681 | Li *et al* ., 2017 |
| *Talonostrea salpinx* | accepted species | *Talonostrea salpinx* | Species reference (holotype) | NMW.Z.2021.009.001 | Kuwait: between Ausherij and Umm al Nimal Island | MZ126560 | MZ099713 | Al-Kandari *et al* ., 2021 |
| *Talonostrea salpinx* | accepted species | *Talonostrea salpinx* | Species reference (paratype) | NMW.Z.2021.009.002/1 | Kuwait: between Ausherij and Umm al Nimal Island | MZ126561 | MZ099714 | Al-Kandari et al., 2021 |
| *Talonostrea salpinx* | accepted species | *Talonostrea salpinx* | Species reference (paratype) | NMW.Z.2021.009.004/1 | Kuwait: Khor al Sabiya | MZ126570 | MZ099725 | Al-Kandari et al., 2021 |
| *Talonostrea salpinx* | accepted species | *Talonostrea salpinx* | Species reference (paratype) | NMW.Z.2021.009.004/2 | Kuwait: Khor al Sabiya | MZ126571 | MZ099726 | Al-Kandari et al., 2021 |
| *Talonostrea talonata* | accepted species | *Crassostrea/Talonostrea talonata* | GenBank species representative | DSL-3 | China: Beibu Bay, Guangxi | KC683515 | KC847133 | Li *et al* ., unpublished GB record |
| *Talonostrea talonata* | accepted species | *Crassostrea/Talonostrea talonata* | GenBank species representative | KX record | Perù | KX364277 | KX364275 | Li *et al* ., 2017 |
| *Talonostrea talonata* | accepted species | UNVERIFIED: *Talonostrea talonata* | GenBank species representative | ID07 | China: Qingdao, Shandong Provice | KT353107 | KT353107 | Mu *et al* ., unpublished GB record |
| *Talonostrea zhanjiangensis* | accepted species | *Crassostrea zhanjiangensis* | GenBank species representative | 1 |  | JX899646 | JX899653 | Wu *et al* ., 2013 |
| *Talonostrea zhanjiangensis* | accepted species | *Crassostrea zhanjiangensis* | GenBank species representative | 2 |  | JX899647 | JX899654 | Wu *et al* ., 2013 |
| *Talonostrea zhanjiangensis* | accepted species | *Crassostrea zhanjiangensis* | GenBank species representative | 3 |  | JX899648 | JX899655 | Wu *et al* ., 2013 |

**References**
de Melo AG, Varela ES, Beasley CR, et al. 2010. Molecular identification, phylogeny and geographic distribution of Brazilian mangrove oysters (Crassostrea). Genetics and Molecular Biology 33: 564–572.
Kim WJ, Dammannagoda ST, Jung H, et al. 2014. Mitochondrial DNA sequence analysis from multiple gene fragments reveals genetic heterogeneity of Crassostrea ariakensis in East Asia. Genes & Genomics 36: 611–624.
Lam K, Morton B 2003. Mitochondrial DNA and morphological identification of a new species of Crassostrea (Bivalvia: Ostreidae) cultured for centuries in the Pearl River Delta, Hong Kong, China. Aquaculture 228: 1–13.
Lazoski C, Gusmão J, Boudry P, et al. 2011. Phylogeny and phylogeography of Atlantic oyster species: evolutionary history, limited genetic connectivity and isolation by distance. Marine Ecology Progress Series 426: 197–212.
Li C, Haws M, Wang H, et al. 2017. Taxonomic classification of three oyster (Ostreidae) species from Myanmar. Journal of Shellfish Research 36: 365–371.
Li C, Wang H, Guo X 2017. Classification and taxonomic revision of two oyster species from Peru: Ostrea megodon (Hanley, 1846) and Crassostrea talonata (Li & Qi, 1994). Journal of Shellfish Research 36: 359–364.
Li C, Wang HY, Liu CF, et al. 2013. Classification and distribution of oysters off coastal Guangxi, China. Oceanologia et Limnologia Sinica 44:1318–1324.
Milbury CA, Gaffney PM 2005. Complete mitochondrial DNA sequence of the eastern oyster Crassostrea virginica. Marine Biotechnology 7: 697–712.
Moreira A, Figueira E, Pecora IL, et al. 2017. Biochemical alterations in native and exotic oyster species in Brazil in response to increasing temperature. Comparative Biochemistry and Physiology Part C: Toxicology & Pharmacology 191: 183–193.
Özcan Gökçek E, Karahan B, Vural P, et al. 2020. First molecular record of the Pacific oyster (Crassostrea gigas, Thunberg 1793) in the Marmara Sea, Turkey. Marine Science and Technology Bulletin 9: 23–31.
Pagenkopp Lohan KM, Hill-Spanik KM, Torchin ME, et al. 2015. Molecular phylogenetics reveals first record and invasion of Saccostrea species in the Caribbean. Marine Biology 162: 957–968.
Pie MR, Ribeiro RO, Boeger WA, et al. 2006. A simple PCR-RFLP method for the discrimination of native and introduced oyster species (Crassostrea brasiliana, C. rhizophorae and C. gigas; Bivalvia: Ostreidae) cultured in Southern Brazil. Aquaculture Research 37: 1598–1600.
Ren J, Hou Z, Wang H, et al. 2016. Intraspecific variation in mitogenomes of five Crassostrea species provides insight into oyster diversification and speciation. Marine Biotechnology 18: 242–254.
Ren J, Liu X, Jiang F, et al. 2010. Unusual conservation of mitochondrial gene order in Crassostrea oysters: evidence for recent speciation in Asia. BMC Evolutionary Biology 10: 394.
Ren J, Liu X, Zhang G, et al. 2009. “Tandem duplication-random loss” is not a real feature of oyster mitochondrial genomes. BMC Genomics 10: 84.
Sekino M, Ishikawa H, Fujiwara A, et al. 2015. The first record of a cupped oyster species Crassostrea dianbaiensis in the waters of Japan. Fisheries Science 81: 267–281.
Sekino M, Yamashita H 2013. Mitochondrial DNA barcoding for Okinawan oysters: a cryptic population of the Portuguese oyster Crassostrea angulata in Japanese waters. Fisheries Science 79: 61–76.
Sharma PP, Zardus JD, Boyle EE, et al. 2013. Into the deep: a phylogenetic approach to the bivalve subclass Protobranchia. Molecular Phylogenetics and Evolution 69: 188–204.
Sigwart JD, Wong NLWS, Esa Y 2021. Global controversy in oyster systematics and a newly described species from SE Asia (Bivalvia: Ostreidae: Crassostreinae). Marine Biodiversity 51: 83.
Suzana M, Mohd Lutfi A, Abdul Hadi A, et al. 2011. Genetic variation in Malaysian oysters: taxonomic ambiguities and evidence of biological invasion. Biological Invasions 13: 1893–1900.
Treviño Zambrano LM, Lodeiros C, Vélez-Falcones JE, et al. 2025. Phylogenetic and morphological analyses of the Manabí oyster, an emerging aquaculture species in Ecuador, reveal its identity as Crassostrea corteziensis (Hertlein, 1951). Marine Biodiversity 55: 120.
Varela ES, Beasley CR, Schneider H, et al. 2007. Molecular phylogeny of mangrove oysters (Crassostrea) from Brazil. Journal of Molluscan Studies 73: 229–234.
Wang P 2013. Morphological characteristics and molecular phylogenetic analysis of the cultured oyster from the Houhai Bay in Putian. Journal of Fisheries Research 35: 100–105.
Willan RC, Nenadic N, Ramage A, et al. 2021. Detection and identification of the large, exotic, crassostreine oyster Magallana bilineata (Röding, 1798) in northern Queensland, Australia. Molluscan Research 41: 64–74.
Wu X, Xiao S, Yu Z 2013. Mitochondrial DNA and morphological identification of Crassostrea zhanjiangensis sp. nov. (Bivalvia: Ostreidae): a new species in Zhanjiang, China. Aquatic Living Resources 26: 273–280.
Wu X, Xu X, Yu Z, et al. 2010. Comparison of seven Crassostrea mitogenomes and phylogenetic analyses. Molecular Phylogenetics and Evolution 57: 448–454.
Xia J, Wu X, Xiao S, et al. 2014. Mitochondrial DNA and morphological identification of a new cupped oyster species Crassostrea dianbaiensis (Bivalvia: Ostreidae) in the South China Sea. Aquatic Living Resources 27: 41–48.
Yu H, Li Q 2011. Mutation and selection on the wobble nucleotide in tRNA anticodons in marine bivalve mitochondrial genomes. PLoS ONE 6: e16147.

## References

Al-Kandari M, Oliver PG, Chen W, Skryabin V, Raghu M, Yousif A, Al-Jazzaf S, Taqi A, AlHamad A. 2020. Diversity and distribution of the intertidal Mollusca of the State of Kuwait, Arabian Gulf. Regional Studies in Marine Science 33: 100905.

Al-Kandari M, Oliver PG, Salvi D. 2021. Molecular and morphological systematics of a new, reef forming, cupped oyster from the northern Arabian Gulf: *Talonostrea salpinx* new species. ZooKeys 1043: 1–20.

Alma L, McElhany P, Crim RN, Newton JA, Maher M, Mickett JB, Padilla-Gamiño JL. 2024. Phenotypic plasticity and carryover effects in an ecologically important bivalve in response to changing environments. Frontiers in Marine Science 11.

Altschul SF, Gish W, Miller W, Myers EW, Lipman DJ. 1990. Basic local alignment search tool. Journal of Molecular Biology 215: 403–410.

Amaral VSD, Simone LRL. 2014. Revision of genus Crassostrea (Bivalvia: Ostreidae) of Brazil. Journal of the Marine Biological Association of the United Kingdom 94: 811–836.

Batista FM, Ben-Hamadou R, Fonseca VG, Taris N, Ruano F, Reis-Henriques MA, Boudry P. 2008. Comparative study of shell shape and muscle scar pigmentation in the closely related cupped oysters Crassostrea angulata, C. gigas and their reciprocal hybrids. Aquatic Living Resources 21: 31–38.

Bayne BL, Ahrens M, Allen SK, D’auriac MA, Backeljau T, Beninger P, Bohn R, Boudry P, Davis J, Green T, Guo X, Hedgecock D, Ibarra A, Kingsley-Smith P, Krause M, Langdon C, Lapègue S, Li C, Manahan D, Mann R, Perez-Paralle L, Powell EN, Rawson PD, Speiser D, Sanchez JL, Shumway S, Wang H. 2017. The Proposed Dropping of the Genus Crassostrea for All Pacific Cupped Oysters and Its Replacement by a New Genus Magallana: A Dissenting View. Journal of Shellfish Research 36: 545–547.

Bayne B, d’Auriac MA, Backeljau T, Beninger P, Boudry P, Carnegie R, Davis J, Guo X, Hedgecock D, Krause M, Langdon C, Lapègue S, Manahan D, Mann R, Powell E, Shumway S. 2019. A Scientific Name for Pacific Oysters. Aquaculture 499: 373.

Beck MW, Brumbaugh RD, Airoldi L, Carranza A, Coen LD, Crawford C, Defeo O, Edgar GJ, Hancock B, Kay MC, Lenihan HS, Luckenbach MW, Toropova CL, Zhang G, Guo X. 2011. Oyster Reefs at Risk and Recommendations for Conservation, Restoration, and Management. BioScience 61: 107–116.

Bickford D, Lohman DJ, Sodhi NS, Ng PKL, Meier R, Winker K, Ingram KK, Das I. 2007. Cryptic species as a window on diversity and conservation. Trends in Ecology & Evolution 22: 148–155.

Botta R, Asche F, Borsum JS, Camp EV. 2020. A review of global oyster aquaculture production and consumption. Marine Policy 117: 103952.

Bouchet P, Gofas S, Salvi D. 2024. The nomenclature of the amphi-Atlantic mangrove oysters. Zoologischer Anzeiger 309: 98–101.

Cavaleiro NP, Lazoski C, Tureck CR, Melo CMR, do Amaral VS, Lomovasky BJ, Absher TM, Solé-Cava AM. 2019. *Crassostrea talonata*, a new threat to native oyster (Bivalvia: Ostreidae) culture in the Southwest Atlantic. Journal of Experimental Marine Biology and Ecology 511: 91–99.

Chakrabarty P, Warren M, Page LM, Baldwin CC. 2013. GenSeq: An updated nomenclature and ranking for genetic sequences from type and non-type sources. ZooKeys 346: 29–41.

Chávez-Villalba J, Mazón-Suástegui JM, Maeda-Martínez AN, García-Morales R, Lodeiros C. 2021. Tropical and Subtropical Ostreidae of the American Pacific: Fisheries, Aquaculture, Management, and Conservation. Journal of Shellfish Research 40: 239–253.

Crocetta F, Mariottini P, Salvi D, Oliverio M. 2015. Does GenBank provide a reliable DNA barcode reference to identify small alien oysters invading the Mediterranean Sea? Journal of the Marine Biological Association of the United Kingdom 95: 111–122.

Dayrat B. 2005. Towards integrative taxonomy. Biological Journal of the Linnean Society 85: 407–415.

De Queiroz K. 2007. Species Concepts and Species Delimitation. Systematic Biology 56: 879–886.

Delcour N, Garzia M, Oliver PG, Berrilli E, Toso A, Bariche M, Albano PG, Mariottini P, Salvi D. 2025. High genetic diversity and lack of structure underlie the invasion history of the non-indigenous oyster *Dendostrea* cf. *crenulifera* (Mollusca, Ostreida, Ostreidae) spreading in the eastern Mediterranean Sea. NeoBiota 101: 277–302.

Evans GA. 1990. Molecular cloning: A laboratory manual. Second edition. Volumes 1, 2, and 3. Current protocols in molecular biology. Volumes 1 and 2. Cell 61: 17–18.

Ferreira JPR, Legat AP, Lazoski C, Freire TB, Gomes CHA de M, de Melo CRM. 2023. A historical and integrative taxonomic account of mangrove oyster species native to the Atlantic American coast: A re-evaluation of Brazilian *Crassostrea* species. Zoologischer Anzeiger 305: 52–81.

Foighil DÓ, Taylor DJ. 2000. Evolution of parental care and ovulation behavior in oysters. Molecular Phylogenetics and Evolution 15: 301–313.

Folmer O, Black M, Hoeh W, Lutz R, Vrijenhoek R. 1994. DNA primers for amplification of mitochondrial cytochrome c oxidase subunit I from diverse metazoan invertebrates. Molecular Marine Biology and Biotechnology 3: 294–299.

Galtsoff PS. 1964. The American oyster, Crassostrea virginica gmelin. US Government Printing Office.

Galvão MSN, Pereira OM, Hilsdorf AWS. 2013. Molecular identification and distribution of mangrove oysters ( Crassostrea) in an estuarine ecosystem in Southeast Brazil: implications for aquaculture and fisheries management. Aquaculture Research 44: 1589–1601.

Garzia M, Gofas S, Mariottini P, Salvi D. 2026. Systematic and Taxonomic Revision of Ostrea stentina Species Complex (Bivalvia: Ostreidae): New Insights From a Topotype-Based Integrative Approach. Zoologica Scripta: 1–18.

Geller J, Meyer C, Parker M, Hawk H. 2013. Redesign of PCR primers for mitochondrial cytochrome c oxidase subunit I for marine invertebrates and application in all-taxa biotic surveys. Molecular Ecology Resources 13: 851–861.

Grabowski JH, Brumbaugh RD, Conrad RF, Keeler AG, Opaluch JJ, Peterson CH, Piehler MF, Powers SP, Smyth AR. 2012. Economic Valuation of Ecosystem Services Provided by Oyster Reefs. BioScience.900–909.

Guo X, Li C, Wang H, Xu Z. 2018. Diversity and evolution of living oysters. Journal of Shellfish Research 37: 755–771.

Hamaguchi M, Manabe M, Kajihara N, Shimabukuro H, Yamada Y, Nishi E. 2017. DNA barcoding of flat oyster species reveals the presence of *Ostrea stentina* Payraudeau, 1826 (Bivalvia: Ostreidae) in Japan. Marine Biodiversity Records 10: 1–10.

Harry HW. 1985. Synopsis of the supraspecific classification of living oysters (Bivalvia: Gryphaeidae and Ostreidae). Veliger.

Hebert PDN, Cywinska A, Ball SL, deWaard JR. 2003. Biological identifications through DNA barcodes. *Proceedings*. Biological Sciences 270: 313–321.

Hsiao ST, Chuang SC, Chen KS, Ho PH, Wu CL, Chen CA. 2016. DNA barcoding reveals that the common cupped oyster in Taiwan is the Portuguese oyster Crassostrea angulata (Ostreoida; Ostreidae), not C. gigas. Scientific Reports 6: 34057.

Hu L, Wang H, Zhang Z, Li C, Guo X. 2019. Classification of small flat oysters of *Ostrea stentina* species complex and a new species *Ostrea neostentina* sp. nov. (Bivalvia: Ostreidae). Journal of Shellfish Research 38: 295–308.

Ignacio BL, Absher TM, Lazoski C, Solé-Cava AM. 2000. Genetic evidence of the presence of two species of Crassostrea (Bivalvia: Ostreidae) on the coast of Brazil. Marine Biology 136: 987–991.

Jörger KM, Schrödl M. 2013. How to describe a cryptic species? Practical challenges of molecular taxonomy. Frontiers in Zoology 10: 59.

Kalyaanamoorthy S, Minh BQ, Wong TKF, Von Haeseler A, Jermiin LS. 2017. ModelFinder: Fast model selection for accurate phylogenetic estimates. Nature Methods 14: 587–589.

Katoh K, Standley DM. 2013. MAFFT multiple sequence alignment software version 7: improvements in performance and usability. Molecular Biology and Evolution 30: 772–780.

Kumar S, Stecher G, Suleski M, Sanderford M, Sharma S, Tamura K. 2024. MEGA12: Molecular Evolutionary Genetic Analysis Version 12 for Adaptive and Green Computing. Molecular Biology and Evolution 41: msae263.

Lam K, Morton B. 2003. Mitochondrial DNA and morphological identification of a new species of Crassostrea (Bivalvia: Ostreidae) cultured for centuries in the Pearl River Delta, Hong Kong, China. Aquaculture 228: 1–13.

Lamarck [J.-B. M.] de. 1819. Histoire naturelle des animaux sans vertèbres. Tome sixième, 1re partie, vi + 343 pp. Paris, published by the author.

Lapègue S, Boutet I, Leitão A, Heurtebise S, Garcia P, Thiriot-Quiévreux C, Boudry P. 2002. Trans-atlantic distribution of a mangrove oyster species revealed by 16S mtDNA and karyological analyses. The Biological Bulletin 202: 232–242.

Lazoski C, Gusmão J, Boudry P, Solé-Cava AM. 2011. Phylogeny and phylogeography of Atlantic oyster species: evolutionary history, limited genetic connectivity and isolation by distance. Marine Ecology Progress Series 426: 197–212.

Littlewood DTJ. 1994. Molecular Phylogenetics of Cupped Oysters Based on Partial 28S rRNA Gene Sequences. Molecular Phylogenetics and Evolution 3: 221–229.

Liu J, Li Q, Kong L, Yu H, Zheng X. 2011. Identifying the true oysters (Bivalvia: Ostreidae) with mitochondrial phylogeny and distance-based DNA barcoding. Molecular Ecology Resources 11: 820–830.

Lodeiros C, Hernández-Reyes D, Cruz-Quintana Y, Rey-Méndez M, González-Henríquez N. 2020. Identificación de la ostra de Portobelo, estuario del río Chone, provincia de Manabí, Ecuador. Foro Iberoamericano de los Recursos Marinos y la Acuicultura.387–393.

Malchus N. 1998. Multiple parallel evolution and phylogenetic significance of shell chambers and chomata in the Ostreoidea (Bivalvia). Bivalves: an eon of evolution: 393–407.

McDougall C, Nenadic N, Richardson M, Healy JM. 2024. Molecular identification of intertidal rock oyster species in north-eastern Australia reveals new candidates for aquaculture. Aquaculture 587: 740838.

MolluscaBase eds. 2026a. MolluscaBase. Crassostreinae Scarlato & Starobogatov, 1979. Accessed at: http://molluscabase.org/aphia.php?p=taxdetails&id=836032 on 2026-08-24.

MolluscaBase eds. 2026b. MolluscaBase. Magallana Salvi & Mariottini, 2016. https://www.marinespecies.org/aphia.php?p=taxdetails&id=836032. Accessed 21 June 2026.

Oliver PG, Garzia M, Paulay G, Salvi D. 2025. On the species identity of a tropical oyster (Bivalvia, Ostreidae, *Dendostrea*) invading the eastern Mediterranean Sea. ZooKeys 1243: 207–224.

Padial JM, Miralles A, De la Riva I, Vences M. 2010. The integrative future of taxonomy. Frontiers in Zoology 7: 16.

Pagenkopp Lohan KM, Hill-Spanik KM, Torchin ME, Strong EE, Fleischer RC, Ruiz GM. 2015. Molecular phylogenetics reveals first record and invasion of Saccostrea species in the Caribbean. Marine Biology 162: 957–968.

Palumbi S, Martin A, Romano S, McMillan W, Stice L, Grabowski G. 1991. The simple fool’s guide to PCR, version 2.0. *University of Hawaii*, Honolulu 45.

Pie MR, Ribeiro RO, Boeger WA, Ostrensky A, Falleiros RM, Angelo L. 2006. A simple PCR-RFLP method for the discrimination of native and introduced oyster species (Crassostrea brasiliana, C. rhizophorae and C. gigas; Bivalvia: Ostreidae) cultured in Southern Brazil. Aquaculture Research 37: 1598.

Puillandre N, Lambert A, Brouillet S, Achaz G. 2012. ABGD, Automatic Barcode Gap Discovery for primary species delimitation. Molecular Ecology 21: 1864–1877.

Quayle DB. 1988. Pacific oyster culture in British Columbia. Canadian Bulletin of Fisheries and Aquatic Sciences 218: 1–241.

Raith M, Zacherl DC, Pilgrim EM, Eernisse DJ. 2015. Phylogeny and species diversity of Gulf of California oysters (Ostreidae) inferred from mitochondrial DNA. American Malacological Bulletin 33: 263–283.

Rambaut A, Drummond AJ, Xie D, Baele G, Suchard MA. 2018. Posterior summarization in Bayesian phylogenetics using Tracer 1.7. Systematic Biology 67: 901–904.

Ratnasingham S, Hebert PDN. 2007. BOLD: The Barcode of Life Data System: Barcoding. Molecular Ecology Notes 7: 355–364.

Reece KS, Cordes JF, Stubbs JB, Hudson KL, Francis EA. 2008. Molecular phylogenies help resolve taxonomic confusion with Asian Crassostrea oyster species. Marine Biology 153: 709–721.

Ronquist F, Teslenko M, van der Mark P, Ayres DL, Darling A, Höhna S, Larget B, Liu L, Suchard MA, Huelsenbeck JP. 2012. MrBayes 3.2: Efficient Bayesian phylogenetic inference and model choice across a large model space. Systematic Biology 61: 539–542.

Salvi D, Al-Kandari M, Oliver PG, Berrilli E, Garzia M. 2022a. Cryptic Marine Diversity in the Northern Arabian Gulf: An integrative approach uncovers a new species of oyster (Bivalvia: Ostreidae), *Ostrea oleomargarita*. Journal of Zoological Systematics and Evolutionary Research 2022: 7058975.

Salvi D, Berrilli E, D’Alessandro P, Biondi M. 2020. Sharpening the DNA barcoding tool through a posteriori taxonomic validation: The case of Longitarsus flea beetles (Coleoptera: Chrysomelidae). PLOS ONE 15: e0233573.

Salvi D, Berrilli E, Garzia M, Mariottini P. 2021. Yet Another Mitochondrial Genome of the Pacific Cupped Oyster: The Published Mitogenome of *Alectryonella plicatula* (Ostreinae) Is Based on a Misidentified *Magallana gigas* (Crassostreinae). Frontiers in Marine Science 8: 741455.

Salvi D, Bertsch H, Cáceres-Martínez J, Cruz-Flores R, Rio-Portilla MAD, Eernisse DJ, Healy JM, Cruz FLDL, Londoño-Cruz E, McDougall C, Oliver GP, Oliverio M, Paniagua C, Willan RC, Zacherl DC, Mariottini P. 2022b. Taxonomic discussion on scientific names for Pacific oysters requires evidence-based arguments and pluralism. Aquaculture 546: 737298.

Salvi D, Garzia M, Giacobbe S, Morabito M, Delcour N, Furfaro G, Mariottini P, Albano PG. 2026a. Tracing the westward front: molecular and morphological evidence of the expansion of the non-native oyster Dendostrea cf. crenulifera (Ostreidae) in the Mediterranean Sea. Scientia Marina 90: e122–e122.

Salvi D, Macali A, Mariottini P. 2014. Molecular phylogenetics and systematics of the bivalve family Ostreidae based on rRNA sequence-structure models and multilocus species tree. PLOS ONE 9: e108696.

Salvi D, Mariottini P. 2017. Molecular taxonomy in 2D: A novel ITS2 rRNA sequence structure approach guides the description of the oysters’ subfamily Saccostreinae and the genus *Magallana* (Bivalvia: Ostreidae). Zoological Journal of the Linnean Society 179: 263–276.

Salvi D, Mariottini P. 2021. Revision shock in Pacific oysters taxonomy: the genus *Magallana* (formerly *Crassostrea* in part) is well-founded and necessary. Zoological Journal of the Linnean Society 192: 43–58.

Salvi D, Oliver PG, Al-Kandari M, Garzia M. 2026b. Generic instability and cryptic diversity in Ostreinae (Ostreidae): revisiting Booneostrea Harry, 1985 and describing Ostrea sorosubucula sp. nov., a new endemic oyster from Kuwait. Invertebrate Systematics 40: IS26013.

Schlick-Steiner BC, Steiner FM, Seifert B, Stauffer C, Christian E, Crozier RH. 2010. Integrative taxonomy: a multisource approach to exploring biodiversity. Annual Review of Entomology 55: 421–438.

Seilacher A, Matyja BA, Wierzbowski A. 1985. Oyster beds: Morphologic response to changing substrate conditions. In: Bayer U,, In: Seilacher A, eds Sedimentary and Evolutionary Cycles. Berlin, Heidelberg: Springer, 421–435.

Sekino M, Yamashita H. 2013. Mitochondrial DNA barcoding for Okinawan oysters: a cryptic population of the Portuguese oyster Crassostrea angulata in Japanese waters. Fisheries Science 79: 61–76.

Sigwart JD, Wong NLWS, Esa Y. 2021. Global controversy in oyster systematics and a newly described species from SE Asia (Bivalvia: Ostreidae: Crassostreinae). Marine Biodiversity 51: 83.

Simone LRL. 2024. New species, misidentifications and problematic taxonomy of some Atlantic South American marine mollusks: a review. Papéis Avulsos de Zoologia 64: e202464031.

Sowerby GBI. 1870. Monograph of the genus *Ostraea*. In: Conchologia Iconica, or, illustrations of the shells of molluscous animals, vol. 18, pl. 1–33 and unpaginated text. L. Reeve & Co., London. [stated dates: pl. 2-5, October 1870; pl. 6-13, January 1871; pl. 14-16, February 1871; pl. 17-27, September 1871; pl. 1, 28-33, November 1871]

Spencer HG, Willan RC, Mariottini P, Salvi D. 2022. Taxonomic consistency and nomenclatural rules within oysters: Comment on Li et al. (2021). Molecular Phylogenetics and Evolution 170: 107437.

Thach NN. 2018. New shells of South Asia. Seashells-Landsnails-Freshwater Shells. 3 New Genera, 132 New Species & Subspecies. 48HRBooks Company, Akron, Ohio, USA.

Toyokawa M, Yurimoto T, Kang BJ, Sultana Z, Aung C. 2025. Systematic position of edible tropical oysters and first record of genus Talonostrea (Ostreidae) in the Myeik coastal area, Myanmar. Molluscan Research 45: 374–384.

Treviño L, Lodeiros C, Vélez-Falcones J, Cáceres-Farias L, González-Henríquez N, Rey-Méndez M, Maeda-Martínez AN, Valentich-Scott P, Oliver PG, Salvi D. 2025. Phylogenetic and morphological analyses of the Manabí oyster, an emerging aquaculture species in Ecuador, reveal its identity as Crassostrea corteziensis (Hertlein, 1951). Marine Biodiversity 55: 120.

Trifinopoulos J, Nguyen LT, von Haeseler A, Minh BQ. 2016. W-IQ-TREE: a fast online phylogenetic tool for maximum likelihood analysis. Nucleic Acids Research 44: W232–235.

Varela ES, Beasley CR, Schneider H, Sampaio I, Marques-Silva NDS, Tagliaro CH. 2007. Molecular phylogeny of mangrove oysters (Crassostrea) from Brazil. Journal of Molluscan Studies 73: 229–234.

Wang H, Guo X, Zhang G, Zhang F. 2004. Classification of jinjiang oysters *Crassostrea rivularis* (Gould, 1861) from China, based on morphology and phylogenetic analysis. Aquaculture 242: 137–155.

Wang Q, Liu H, Teng W, Yu Z, Liu X, Xie X, Yue C, Li D, Liang M, Li Q. 2021. Characterization of the complete mitochondrial genome of Alectryonella plicatula (Bivalvia: Ostreidae). Mitochondrial DNA Part B 6: 1581– 1582.

Wang H, Qian L, Liu X, Zhang G, Guo X. 2010. Classification of a common cupped oyster from Southern China. Journal of Shellfish Research 29: 857–866.

Wang H, Zhang G, Liu X, Guo X. 2008. Classification of Common Oysters from North China. Journal of Shellfish Research 27: 495–503.

Will KW, Mishler BD, Wheeler QD. 2005. The Perils of DNA Barcoding and the Need for Integrative Taxonomy. Systematic Biology 54: 844–851.

Willan RC. 2021. *Magallana* or mayhem? Molluscan Research 41: 75–79.

Wu X, Xiao S, Yua Z. 2013. Mitochondrial DNA and morphological identification of *Crassostrea zhanjiangensis* sp. nov. (Bivalvia: Ostreidae): A new species in Zhanjiang, China. Aquatic Living Resources 26: 273–280.

Yu Z, Kong XiaoYu KX, Zhang LiuSuo ZL, Guo X, Xiang JianHai XJ. 2003. Taxonomic status of four Crassostrea oysters from China as inferred from mitochondrial DNA sequences. Journal of Shellfish Research 22: 31–38.

